# SWAPS-FFM: Feature Morphology and Context-Aware Image-based Match-Between-Runs for Deep and Consistent MS1 Quantification in ddaPASEF

**DOI:** 10.64898/2026.12.16.774484

**Authors:** Zixuan Xiao, Stephanie Kaspar-Schönefeld, Philipp Strohmidel, Katharina Joham, Johanna Tüshaus, Bernhard Kuster, Mathias Wilhelm

## Abstract

Match-between-runs (MBR) mitigates missing values in data-dependent acquisition (DDA) proteomics by transferring peptide identifications across liquid chromatography–mass spectrometry (LC-MS) runs using precursor *m/z*, retention time (RT), and ion mobility (IM). However, conventional MBR frames transfer as an asymmetric identification-to-feature problem, relying on per-run peak tracing and scalar descriptors while ignoring feature morphology and local spectral neighborhood context. Here, we introduce Feature-Feature Match (FFM), built on the Scan-Wise Activation and Peak Selection (SWAPS) framework. The resulting open-source Python package, SWAPS-FFM, is compatible with FragPipe, MaxQuant, and Sage and reframes MBR as a direct comparison between observed 2D (RT × IM) activation images deconvoluted from PASEF data. FFM aligns and averages per-run activation images into a denoised consensus representation, applies watershed segmentation to define unified peak boundaries, and extracts morphological and contextual descriptors. Local bounding-box decoy swapping combined with Percolator provides a target–decoy FDR estimate for each transfer. Benchmarked on timsTOF HT and timsTOF Ultra AIP datasets, SWAPS-FFM achieved 96.4% data completeness across 10 HeLa replicates, and increased quantifiable proteins by 21% on a human–yeast–*E. coli* (HYE) mixture while maintaining quantification accuracy via dataset-level noise-floor subtraction. Evaluated on a three-proteome entrapment (HeLa + HYE) setup, SWAPS-FFM consistently outperformed existing MBR methods by maximizing target match recovery while effectively suppressing false transfers. Across a low-input K562 dilution series, declining signal-to-noise drastically lowered SWAPS-FFM’s MBR fill rate at 1% FDR, yet transferred matches retained high replicate intensity correlation even at relaxed FDR thresholds. Applied to 41 runs spanning 14 human brain regions, SWAPS-FFM quantified 27% more proteins per run and expanded region-specific differential abundance and pathway coverage, establishing a sensitive, robust MBR solution for label-free ddaPASEF proteomics.

**In Brief:** Stochastic precursor sampling causes missing values in label-free ddaPASEF proteomics. We developed SWAPS-FFM, an open-source Python tool that reframes match-between-runs as direct 2D (RT × IM) activation image matching rather than identification-to-feature transfer. By integrating consensus watershed segmentation, morphological and contextual descriptors, and local bounding-box decoy-based FDR estimation, SWAPS-FFM increases precursor and protein quantification depth across FragPipe, MaxQuant, and Sage searches while maintaining quantitative accuracy and consistency across dilution series and human brain tissue.

## Introduction

Quantitative proteomics by label-free liquid chromatography–tandem mass spectrometry (LC-MS/MS) enables the measurement of thousands of proteins across biological samples, but its sensitivity is fundamentally limited by the stochastic nature of data-dependent acquisition (DDA)(1). In DDA, precursor ions are selected for fragmentation in real time based on MS1 signal intensity, meaning that not every peptide present in a sample generates a tandem mass spectrum in every run. The resulting missing values, i.e., peptides detected in some runs but absent from others, reduce proteome coverage across experimental cohorts, weaken statistical power for differential analysis, and complicate biological interpretation(2). Missing values are not uniformly distributed. They are disproportionately enriched among lower-abundance peptides and are exacerbated by short LC gradients and limited sample amounts, precisely the conditions increasingly demanded by clinical proteomics, single-cell approaches, and high-throughput screening workflows (3, 4).

Match-between-runs (MBR) is the most widely adopted computational strategy to mitigate missing values in DDA proteomics. If a peptide is confidently identified by MS/MS in one or more (donor) runs, its chromatographic retention time (RT) and precursor mass (m/z) can be used to locate the corresponding MS1 signal in (acceptor) runs where no fragmentation spectrum was acquired. This allows intensity-based quantification without a direct MS/MS identification (5, 6). MBR is implemented in widely used proteomics platforms including MaxQuant (5, 6) and IonQuant within the FragPipe suite (7), and has been shown to substantially increase the number of quantified peptides and proteins across replicate experiments.

In principle, MBR specificity should improve when additional scalar descriptors are available to constrain cross-run matching. The introduction of trapped ion mobility spectrometry (TIMS) and the PASEF acquisition scheme on the timsTOF platform has added a third analytical dimension, ion mobility (IM), to every LC-MS measurement (3, 8). Trapped ion mobility separation substantially increases the analytical peak capacity of ddaPASEF. It reduces precursor spectral complexity, increases the number of interference-free MS1 features and cofragmentation-free spectra, mitigates precursor co-isolation (9), and enables sensitive acquisition even with short gradients (10) and sub-nanogram sample inputs (11). Updated MBR implementations for timsTOF data incorporate IM as an additional matching coordinate in MaxQuant (12) and IonQuant (13). Despite this additional matching dimension, missing values remain a persistent challenge in ddaPASEF. Even across technical replicates of a standard sample, a substantial proportion of quantified precursors is missing in any given run. Overcoming this completeness ceiling has been a primary motivation for data-independent acquisition (diaPASEF), which deterministically fragments precursor populations across every injection (10). This ceiling reflects limitations of existing MBR approaches.

A closer examination of how existing MBR algorithms operate reveals two distinct limitations. The first lies in peak tracing itself, the step that extracts a candidate MS1 feature from raw signal before any transfer is scored. MaxQuant performs full four-dimensional feature detection separately on every run prior to any cross-run alignment (12). IonQuant instead traces a peak on demand rather than pre-computing a full feature list, deriving the coordinate window it searches from the donor-to-acceptor apex offset distribution for that run pair (13). In both implementations, each run’s local MS1 landscape is resolved in isolation. The detected feature is therefore not guaranteed to be consistent across runs, since each run’s independent noise can shift or suppress it differently. Additionally, overall sensitivity is capped by tracing itself, i.e., a peptide whose feature is never traced in a given run cannot be transferred, however well it might otherwise score.

The second is a conceptual asymmetry at the core of conventional MBR scoring, where MBR is framed as an identification-to-feature problem. A peptide identification established by MS/MS in a donor run, defined by its theoretical m/z and aligned donor RT and IM, is used to locate and trace the most plausible MS1 signal within a tolerance window in an acceptor run (5, 7). In IonQuant specifically, once a candidate peak is traced, the transfer is scored using a linear discriminant analysis (LDA) model trained on five scalar features, namely the deviation in RT between donor and acceptor, the deviation in IM, the Kullback-Leibler divergence between the traced and theoretical isotope distribution, the mass error of the traced peak, and its log-transformed intensity (7, 13). This is not a symmetric comparison, since one side is a theoretical construct derived from a peptide sequence while the other is an observed signal. Such asymmetry also restricts the descriptor space, leaving substantial discriminative information unused. MS1 signals in ddaPASEF data carry rich morphological structure. Each precursor ion produces a characteristic intensity distribution across the RT and IM dimensions that reflects its chromatographic peak shape, isotope envelope, and local spectral neighborhood. Two co-eluting peptides with near-identical m/z and IM apex values may nevertheless exhibit distinct feature morphologies or neighborhood contexts. Our previously introduced Scan-Wise Activation and Peak Selection (SWAPS) framework (14) addresses this representation gap by deconvoluting MS1 signals using peptide isotope pattern models into structured 2D (RT × IM) activation images for each identified precursor ion, enabling direct signal-to-signal comparison across runs.

Here we introduce Feature-Feature Match (FFM), built on the SWAPS framework. The resulting open-source Python package, SWAPS-FFM, is compatible with FragPipe, MaxQuant, and Sage and leverages these 2D activation images to address both limitations, enabling MBR transfer and MS1 quantification with target–decoy FDR estimation. Rather than asking how well an acceptor-run MS1 feature agrees with a donor identification’s observed coordinates, FFM directly compares observed activation images across runs. It aligns and merges anchored signals into a denoised consensus representation and applies image segmentation to extract morphological and local spectral neighborhood descriptors, which are scored against decoys. Benchmarked against IonQuant across timsTOF HT and timsTOF Ultra datasets spanning varying sample inputs, LC gradients, and a 41-run human brain region cohort, SWAPS-FFM substantially increases data completeness (up to 96.4% across HeLa replicates) and proteome depth while maintaining high replicate quantification consistency and accuracy under FDR control.

## Experimental Procedures

### Experimental Design and Statistical Rationale

To evaluate transfer sensitivity, FDR calibration, quantification accuracy, low-input robustness, and biological utility, SWAPS-FFM was benchmarked against IonQuant (13) (and, where noted, MaxQuant (12) and Sage (15)) across four ddaPASEF datasets. First, FDR estimation was evaluated using a three-proteome entrapment design combining 10 HeLa-only runs and 10 human–yeast–*E. coli* (HYE) proteome mixture runs (5-min nanoflow gradient), where yeast or *E. coli* transfers into HeLa-only runs served as ground-truth false positives. A 30-min microflow dataset of 2 HeLa and 2 HYE runs was analyzed in the same way. Data completeness and replicate intensity correlation (Pearson r of log2 intensities of shared quantified precursors across all 45 run pairs) were then assessed on the 10 HeLa-only technical replicates. Second, quantification accuracy and precision were evaluated on two defined-ratio HYE mixtures, Mix A and Mix B, with expected log2 B/A ratios of 0 for human, −1 for yeast, and +2 for *E. coli*. Each mix was measured in 5 technical replicates (200 ng, 5-min nanoflow) and in 4 technical replicates (5 µg, 30-min microflow), and nonzero intensity was required in ≥3 and ≥2 replicates per mix, respectively. Third, low-input behavior was assessed on a K562 dilution series (5 ng, 1 ng, 250 pg, and 125 pg; 10 technical replicates each, 40 runs total) by comparing MBR fill rates and pairwise replicate intensity correlations (45 pairs per input) across 1%, 5%, and 10% FDR cutoffs. Fourth, biological applicability was evaluated on 41 runs spanning 13 FFPE human brain regions and 1 fresh-frozen cortex sample with three replicates per group (16). The olivary body (n = 2) was excluded from group testing, leaving 13 groups of n = 3. directLFQ (17) protein intensities were median-ratio normalized using proteins quantified in ≥70% of runs, log2-transformed, and analyzed without imputation (requiring ≥3 values per group). Global differences were tested by one-way ANOVA and pairwise differences across all 78 region pairs by empirical-Bayes moderated Welch’s t-tests with Benjamini–Hochberg adjustment (adjusted p < 0.05). Test calibration was verified using 10 label-preserving permutations across the 41 runs. Pathway over-representation (GO and KEGG) (18, 19) was assessed per tool and region via one-sided hypergeometric tests (Benjamini–Hochberg FDR < 0.05) for proteins significantly elevated in ≥3 pairwise comparisons across the 12 FFPE regions. Unless otherwise stated, SWAPS-FFM transfers were filtered at 1% FDR using bbox_swap decoys and Percolator mix-max post-processing.

### Dictionary Construction with Multiple Search Engine Support

FFM ingested direct MS/MS identifications from MaxQuant(12) evidence.txt files, optionally rescored by Oktoberfest(20), FragPipe(13) PSM tables, and Sage(15) via format-specific parsers that harmonize outputs into a canonical table. Peptides were grouped by sequence, modification, and charge state into precursors, each assigned a unique m/z-rank integer index (mz_rank).

Rather than using fixed tolerances, RT and IM (1/K0) activation image windows are derived empirically per precursor from observed apex and peak-width statistics across runs, with single-observation standard deviations imputed from global means and maximum peak widths clipped to the 1st–99th percentiles. For both RT and IM, each window extends symmetrically beyond the observed minimum and maximum apex values by the sum of the apex standard deviation, clipped maximum peak width, and peak-width standard deviation. These windows are built on a consensus RT and 1/K0 axis and mapped onto each run’s own axis through per-run offset curves, so that systematic elution or mobility-calibration drift in a run does not misplace its window. The offsets are fitted from precursors identified by MS/MS in at least three runs, alternating over 10 iterations between a per-precursor consensus value and per-run median residuals in consensus bins of 0.25 min (RT) and 0.02 V·s/cm² (1/K0). Bins with fewer than 20 anchors in a run are interpolated from neighboring supported bins, and the curves are smoothed over three bins. Remaining dictionary properties follow SWAPS (14) (full details in Supplementary Methods).

### Feature-Feature Match

For each precursor, FFM collected 2D (RT × IM) activation images across all runs (run-images), which were generated by the Scan-Wise Activation step (14). These run-images were categorized into three groups. The Reference, defined as the run-image with the highest-scoring peptide-spectrum match (PSM) for that precursor, served as the alignment template and activation anchor, i.e., the MS/MS identification coordinate. Quant_Only run-images, representing runs with an MS/MS identification not selected as Reference, served as additional anchors. Match run-images represented anchor-free targets eligible for transfer. All images were log2-transformed and resized to the Reference images. In individual alignment, a ±30% anchor-centered template patch was extracted from the reference and matched to each non-reference image via normalized cross-correlation (NCC)(21), applying the resulting integer (ΔRT, ΔIM) shift. To let this search reach shifts of up to ±50% of the image, each image was zero-padded along RT by half the template height. Because the per-run RT and IM windows already place every run’s image on a common axis, FFM by default scored each candidate at zero shift rather than at the unconstrained optimum. The template matching score at zero shift, the unconstrained shift, and its score gain were retained for downstream scoring.

To define a shared quantification boundary, aligned images from MS/MS-identified runs were averaged pixel-wise in linear intensity space, denoised with a Gaussian filter (size [1, 2] in RT and IM), cleaned by removing connected components below three pixels, and transformed via log2(1 + x). Watershed segmentation (22, 23) was then applied to the denoised consensus using prominence-based seed detection. Activation anchors were snapped to the nearest local peak within their watershed basin (allowing up to a 10-pixel per-axis jump from background) to select target labels. If segmentation yielded no peaks or target spans fell below 2 RT or 5 IM pixels, FFM fell back to a ±30% rectangular bounding box centered on the mean anchor.

### False Discovery Rate Estimation

#### Target-Decoy Approach

To estimate false transfer rates, FFM generates decoy activation images by corrupting each candidate’s raw activation image using one of two benchmarked strategies. The peptide_swap strategy replaces the entire raw activation image with that of a foreign precursor, taken from the foreign precursor’s own RT and IM window and resized to the target image dimensions. The bbox_swap strategy (production default) replaces only an anchor-centered bounding box, with a half-width of 30% of each image dimension, by the corresponding center-cropped patch from a foreign precursor, and draws a new foreign precursor up to five times if the sampled patch is all-zero. In both strategies, the foreign precursor is drawn uniformly at random from the other precursors processed in the same batch, a block of at most 500 precursors that are contiguous in m/z rank, without further restriction on RT, IM, charge, or sequence. A new foreign precursor is drawn independently for each non-reference run, while the reference run image is kept unchanged. Multiple decoy strategies can be evaluated simultaneously, each contributing its own labeled decoy entry. Every decoy image is aligned to the target’s reference template using the same alignment procedure, but no consensus segmentation is recomputed on decoys; instead, decoy peak properties and descriptors are extracted using the target’s existing consensus watershed label mask. Prior to feature normalization and scoring, an intensity pre-filter (default threshold 100) removes target and decoy matches whose segmented total intensity falls below the cutoff.

#### Feature Set and Normalization

Each candidate-run match is described by 13 scoring features spanning alignment agreement, consistency with the expected per-run position, local peak morphology, and spectral neighborhood context (Table 1). Because candidates are scored at zero shift by default, the 10 core features are supplemented by three discrepancy features comparing the forced (0, 0) shift against the unconstrained alignment optimum. Beyond per-(reference run, matched run) z-score normalization of RT and IM shifts—computed from target rows only and applied identically to targets and decoys—no table-wide normalization is applied outside Percolator’s internal standardization. Full mathematical details of descriptor extraction are provided in the Supplementary Methods.

**Table 1.** Features used for FDR scoring in SWAPS-FFM.

| **Feature(s)** | **Pipeline Step** | **Generation / Definition** |
|---|---|---|
| Absolute scaled RT and IM shifts | Image Alignment & Feature Normalization | Absolute z-scores of the unconstrained RT and IM shifts (rt_shift, im_shift), normalized per (reference, matched) run pair using target-only mean and SD (signed z-scores excluded). |
| Template matching score | Image Alignment | Normalized cross-correlation (NCC) score at zero shift between the candidate image and the ±30% reference template. |
| Alignment discrepancies (delta_shift_rt, delta_shift_im, delta_template_matching_score) | Image Alignment | Differences in RT shift, IM shift, and NCC score between the zero shift and the unconstrained optimum. |
| SIFT similarity and distance (sift_similarities, sift_distance) (24) | Image Descriptor Generation | 128-D SIFT descriptors computed at the snapped anchor on 8-bit min-max normalized log2 images (patch size 60% of shorter side, 0° orientation); raw Euclidean distance (d) and similarity exp(−d / 362). |
| Zernike similarity and distance (zernike_similarities, zernike_distance) (25) | Image Descriptor Generation | Degree-8 Zernike moments on the segmented bounding-box crop (padded to ≥18 px, 1st–99th percentile clipped and 8-bit normalized); L2-normalized Euclidean distance and log-rescaled cosine similarity, −log(1 − sim + 10<sup>−8</sup>). |
| RT and IM profile correlations (rt_profile_corr, im_profile_corr) | Consensus Segmentation | Pearson correlation between each run's 1D RT and IM intensity profiles and the consensus profiles within the segmented peak. |
| Confounding candidate count | Consensus Segmentation | Number of co-eluting confounding precursor candidates overlapping the local peak region. |

#### Scoring Workflow

Although feature values are computed across all runs, only anchor-free Match candidates are scored, while MS/MS-confirmed Reference and Quant_Only observations are accepted directly. Three training schemes are available: (i) All targets are trained semi-supervised with Percolator (v3.07.1) (26, 27) in separate target-decoy mode (-I separate, default). (ii) MS/MS-trusted targets, i.e., Reference and Quant_Only observations paired 1:1 with decoys, are trained semi-supervised in Percolator, and the frozen weights are applied statically (--static --init-weights) (28) to score all candidates. (iii) The same trusted pool is fit with a supervised linear support vector classifier using cross-validated class-weight grid search following mokapot (29). Semi-supervised outputs are post-processed via target-decoy competition (-Y) or mix-max (-y, default) (30), and transferred candidates are filtered at 1% FDR before downstream quantification.

### Precursor and Protein Quantification

Precursor quantification was computed as the sum of segmented areas on each raw run-image. Independently of FDR estimation, a dataset-level background intensity (noise_mean) was estimated by pooling nonzero raw pixels from 100 randomly sampled precursors across all runs and fitting a two-component Gaussian mixture model seeded from kernel density local maxima. After FDR filtering, each quantified peak’s estimated background (segmented peak area × noise_mean) was subtracted from its summed intensity (clipped at zero). Full algorithmic details are provided in the Supplementary Methods.

Quantified peak areas from FFM-transferred precursors, together with directly identified peaks, were reformatted into the directLFQ aq_reformat tab-separated format. Each precursor was identified by its mz_rank index, and protein identifiers were carried over from the reference dictionary. Protein-level label-free quantification was performed by directLFQ’s ion-based normalization and protein intensity estimation algorithm (17).

## Datasets Acquisition

Benchmark datasets consist of 5-min and 30-min active gradient setup. All 5-min active gradient datasets containing samples listed in Table 2 were separated on a nanoElute 2 nano-LC system (Bruker Daltonics) using an Aurora Rapid C18 column (IonOpticks, 5 cm × 75 µm) held at 50 °C, with 1 µL injected per sample. Mobile phase A was 0.1% formic acid in water and mobile phase B was 0.1% formic acid in acetonitrile. Peptides were eluted at 500 nL/min with a 5-min active gradient from 3% to 40% B within a total run time of 7 min, corresponding to approximately 100 samples per day. The timsTOF HT and the timsTOF Ultra AIP (Bruker Daltonics) were operated with the same ddaPASEF method. Each acquisition cycle consisted of one MS1 TIMS ramp and five PASEF MS/MS ramps with a ramp time of 100 ms each, giving a cycle time of 0.64 s. Spectra were recorded from m/z 100 to 1700 over an ion mobility range of 1/K0 = 0.85–1.30 V·s/cm². Precursors with charge states 2 to 4 were selected for fragmentation using an intensity threshold of 1,600 and a target intensity of 12,000. Collision energy was ramped linearly from 20 eV at 1/K0 = 0.60 V·s/cm² to 59 eV at 1/K0 = 1.60 V·s/cm². The 30-min benchmark datasets were acquired on a Vanquish Neo UHPLC (Thermo Fisher Scientific) operated in microflow mode at 50 µL/min, coupled via a VIP-HESI source to a timsTOF HT (Bruker Daltonics). Peptides were separated on a PepMap C18 column (Thermo Fisher Scientific; 1 mm × 15 cm, 2 µm) at 60 °C with a 30-min gradient from 3% to 44% B (A: 0.1% formic acid and 3% DMSO in water; B: 80% acetonitrile, 0.1% formic acid and 3% DMSO). ddaPASEF acquisition used one MS1 TIMS ramp and 7 PASEF MS/MS ramps of 100 ms (cycle time 0.85 s), m/z 100–1700, 1/K0 0.85–1.30 V·s/cm², charge states 2–4, an intensity threshold of 1,600 and a target intensity of 12,000, with collision energy ramped linearly from 29 eV at 1/K0 = 0.60 V·s/cm² to 59 eV at 1/K0 = 1.60 V·s/cm². They comprise two HeLa runs and four runs each of HYE Mix A and Mix B, prepared separately from the 5-min HYE samples but with the same species ratios (Table 2). One run of each mix was combined with the two HeLa runs for the 30-min HeLa+HYE entrapment benchmark.

**Table 2.** Benchmark datasets.

| **Dataset** | **Sample** | **Injected amount** | **Technical replicates** | **LC–MS platform** |
|---|---|---|---|---|
| HeLa-only (5 min) | In-house HeLa digest | 200 ng | 10 | timsTOF HT |
| HYE Mix A (5 min) | In-house digests of HeLa : yeast : *E. coli* digests, 65 : 30 : 5 | 200 ng | 5 | timsTOF HT |
| HYE Mix B (5 min) | In-house digests of HeLa : yeast : *E. coli* digests, 65 : 15 : 20 | 200 ng | 5 | timsTOF HT |
| K562 dilution series (5 min) | Commercial K562 digest (Promega, V6951) | 5 ng, 1 ng, 250 pg, 125 pg | 10 per amount | timsTOF Ultra AIP |
| HeLa-only (30 min) | In-house HeLa digest | 5 µg | 2 | timsTOF HT |
| HYE Mix A (30 min) | In-house digests of HeLa : yeast : E. coli digests, 65 : 30 : 5 | 5 µg | 4 | timsTOF HT |
| HYE Mix B (30 min) | In-house digests of HeLa : yeast : E. coli digests, 65 : 15 : 20 | 5 µg | 4 | timsTOF HT |

### Brain Region Sample Preparation and Data Acquisition

The human brain tissue was obtained and analyzed in a previous study (16), which was approved by the ethics committee of the Medical Faculty of the University Hospital Rechts der Isar, Technical University of Munich (project no. 176/21 S). PLACEHOLDER: informed consent / body donation statement. In brief, 5 × 5 × 5 mm tissue cubes of 13 regions were dissected from one formalin-fixed postmortem human brain, and fresh-frozen cerebral cortex was taken from a second donor. FFPE tissue was deparaffinized with xylene, decrosslinked in 4% SDS at 95 °C with focused ultrasonication, and proteins were digested with trypsin following an automated SP3 protocol. For each region and the fresh-frozen cortex, three replicates of 5 µg peptides were analyzed (two for the olivary body, 41 runs in total). The acquisition setup is the same as the 30min benchmark datasets except for the ddaPASEF acquisition used one MS1 TIMS ramp and 10 PASEF MS/MS ramps.

## Datasets Analysis with Search Engines

All raw files acquired with ddaPASEF were searched with FragPipe (v23.1) with DDA+ (31) mode using the LFQ-MBR workflow with MSFragger (version 4.3), MSBooster (version 1.3.17) (32), and Percolator (v3.07.1) (26), and IonQuant (version 1.11.11) (7, 13). HeLa, K562 and brain region samples were searched against the *Homo sapiens* (UP000005640) reviewed, canonical FASTA with common contaminants downloaded via FragPipe (20,453 entries, date: 16.08.2025). Samples of the human, yeast, and *E. coli* proteome mixture (HYE) were searched against a combined database from *Homo sapiens* (UP000005640), *Saccharomyces cerevisiae* (UP000002311), and Escherichia coli (UP000000625). This database was also reviewed and canonical, included common contaminants, and was downloaded via FragPipe (30,919 entries, date: 02.12.2025). All technical replicates from the same sample and acquisition method were searched together. MSFragger searched with strict trypsin specificity (cleavage C-terminal to K and R) allowing up to two missed cleavages, peptide lengths of 7–50 residues, precursor and fragment mass tolerances of ±20 ppm with mass calibration and parameter optimization, and isotope errors of 0, 1 and 2. Carbamidomethylation of cysteine was set as a fixed modification, and methionine oxidation and protein N-terminal acetylation as variable modifications (at most three per peptide). MSBooster predicted retention time, ion mobility and fragment spectra with its DIA-NN models, Percolator rescored PSMs, and Philosopher filtered PSMs, ions, peptides and proteins at 1% FDR (sequential filtering, picked protein FDR). IonQuant quantified MS1 features with m/z, RT and IM tolerances of 10 ppm, 0.4 min and 0.05 V·s/cm², using MaxLFQ and normalization, and transferred identifications by MBR at 1% ion FDR. For IonQuant MBR, the HeLa, HYE and K562 datasets used RT and IM tolerances of 0.05 min and 0.025 V·s/cm² with all other runs as donors, which yielded more transfers at a given ion FDR than the FragPipe defaults; the brain region dataset used the defaults (1 min, 0.05 V·s/cm², 10 top-correlated donor runs), which performed better there. The fractionated reference data of the brain region samples (16) (48 fractions per sample, 1,968 runs; PXD041928) were searched with the same FragPipe workflow, parameters and human FASTA, but without MBR, with the 48 fractions of each sample combined into one experiment. This search identified a median of 183,422 precursors and 11,079 proteins per sample by MS/MS. A precursor or protein was considered confirmed in a region if any sample of that region identified it by MS/MS.

All the 5-minute LC gradient raw files were also searched with MaxQuant (version 2.6.2.0) (12) and Sage (version 0.15.0-beta.2) (15), searching technical replicates of the same sample together (all 20 runs for HeLa+HYE). MaxQuant used default parameters (trypsin/P, up to two missed cleavages, carbamidomethylation of cysteine as fixed, oxidation of methionine and protein N-terminal acetylation as variable modifications, 1% PSM and protein FDR) with match between runs enabled (matching time window 0.4 min, ion mobility window 0.05). Sage used trypsin with up to two missed cleavages, the same modifications, precursor and fragment tolerances of ±20 and ±25 ppm, chimeric search, and label-free quantification with a peptide q-value of 0.01, and default parameters otherwise. Sage identifications were filtered at 1% spectrum, peptide and protein q-value and its quantifications at an LFQ q-value of 0.05. HeLa and K562 samples were searched against the Homo sapiens (UP000005640) reviewed, canonical FASTA (20,376 entries, date: 19.04.2022). HYE samples were searched against a combined database of this FASTA, *S. cerevisiae* (UP000002311; 9,844 entries, date: 14.07.2022) and *E. coli* (UP000000625; 4,400 entries, date: 23.05.2022), 34,620 entries in total. MaxQuant additionally included its built-in contaminant list.

## Brain Region Dataset Downstream Analysis

directLFQ protein intensities from SWAPS-FFM and IonQuant were median-ratio normalized using proteins detected in at least 70% of runs, log2-transformed, and analyzed without imputation. A protein entered a test for a group only if it had at least three quantified values in that group. The olivary body (two replicates) therefore could not be tested, which left 13 groups of three replicates (12 FFPE regions and the fresh-frozen cortex). Differences among groups were tested per protein by one-way ANOVA, and between each of the 78 group pairs by Welch’s t-test with empirical-Bayes moderation of the per-protein variance towards a prior fitted across all proteins in that comparison (33). The log2 fold change was the difference of the group means, and p-values came from the t distribution with the moderated degrees of freedom. p-values were Benjamini–Hochberg adjusted across proteins, separately for each pairwise comparison, and adjusted p<0.05 was considered significant.

To test whether either tool over-calls, region labels were shuffled across the 41 runs 10 times with group sizes preserved, and the group filter, moderated Welch tests and adjustment were repeated. Because every significant call under shuffled labels is a false positive, the false-positive rate was the fraction of tests with raw p<0.05, 0.01 and 0.001, and the empirical FDR the mean number of calls at adjusted p<0.05 across permutations divided by the number with true labels.

A protein was region-specific if it was significantly higher in that region (adjusted p<0.05) in at least three pairwise comparisons against the other FFPE regions; the fresh-frozen group was excluded, leaving 12 regions. UniProt accessions were mapped to gene symbols through the UniProt REST API (34), and contaminants and non-human entries were removed. Over-representation of GO (18) Biological Process, Molecular Function and Cellular Component terms (2023) and KEGG pathways (2021 Human) (19) was tested with a one-sided hypergeometric test using gseapy 1.3.1 (35), separately for each tool and region. The background was all genes tested in at least one comparison of that tool, and p-values were Benjamini–Hochberg adjusted per tool, region and library. A term was enriched at FDR<0.05, and shared when enriched with both tools for the same region and library. For shared terms, we compared the number of quantified members (K), the number of region-specific members (k), the −log10 FDR, and the fold enrichment (k / region-specific proteins) / (K / background genes). A term was robust if it stayed enriched when region-specific was defined more strictly (at least five comparisons, absolute log2 fold change of at least 0.585).

## Runtime Comparisons

SWAPS-FFM benchmarks were run on a Slurm-managed compute cluster on nodes equipped with Intel Xeon Gold 6148 CPUs @ 2.40 GHz (2 sockets × 20 cores, 40 physical cores / 80 threads per node). Jobs requested 16–32 CPU cores and 180–750 GB memory depending on dataset size; actual usage of CPU, memory and compute time is presented in the results section.

## Results

### SWAPS-FFM workflow integrates feature topology and neighborhood context

We reframed the MBR problem as an image-matching problem in the precursor signal space across retention time (RT) and ion mobility (IM) dimensions. The pipeline builds on Scan-Wise Activation and Peak Selection (SWAPS) (14), which deconvolutes the MS1 data into precursor activations, and performs peak selection with a new Feature-Feature Match (FFM) algorithm (Figure 1). SWAPS-FFM is available as an open-source Python package with command-line interface (CLI) https://github.com/wilhelm-lab/SWAPS.

**Figure 1.**
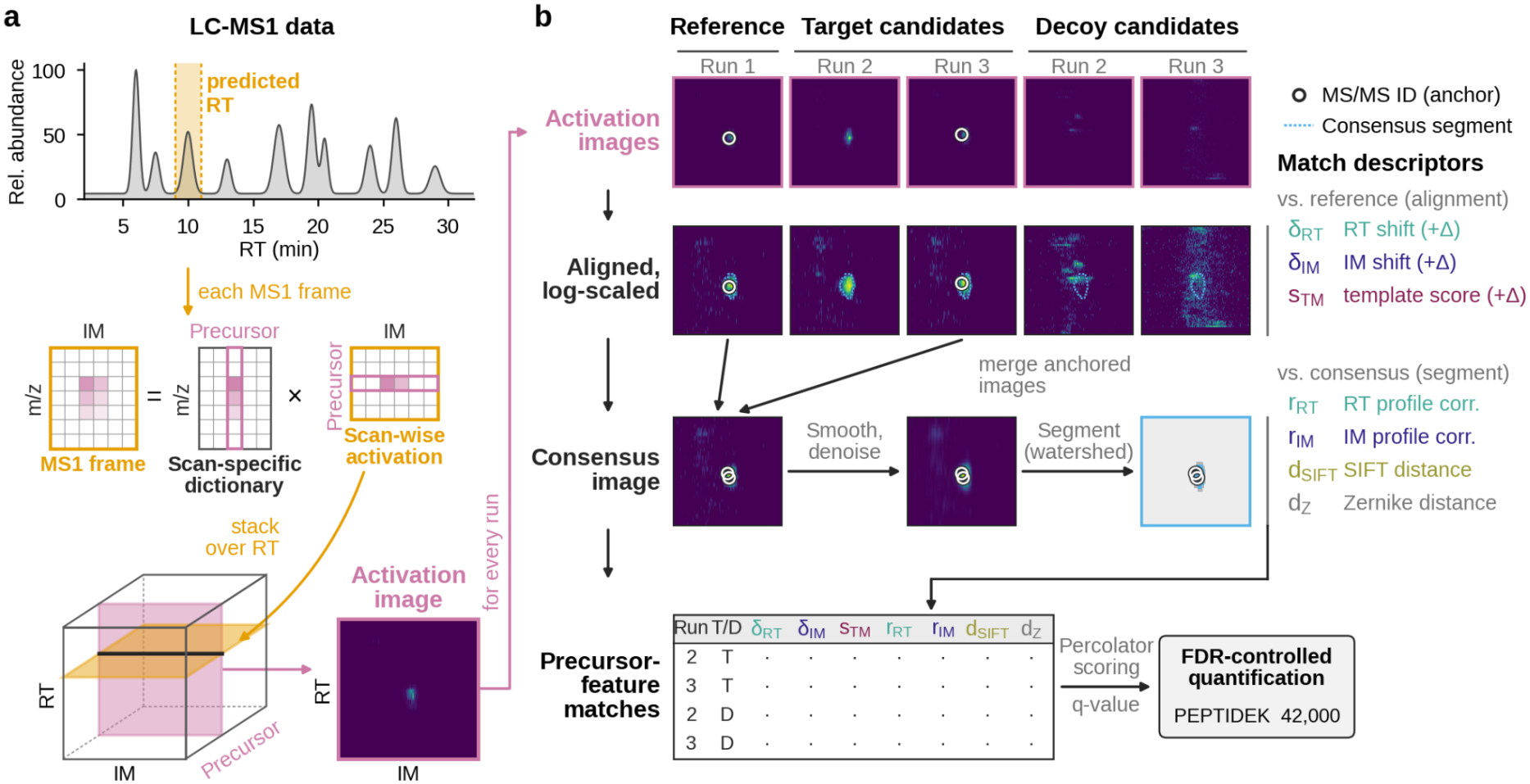
Overview of the SWAPS-FFM workflow. (a) Generation of scan-wise activation images. Each MS1 frame (m/z × IM; orange) within a precursor’s predicted RT window is deconvoluted as the product of a scan-specific dictionary (m/z × precursor), whose columns hold the precursors’ isotope envelopes, and a scan-wise activation matrix (precursor × IM). For one precursor (pink), its dictionary column times its activation row gives its contribution to the frame. Stacking the activations over RT gives a precursor × IM × RT cube. A fixed-RT slice (orange) is one scan-wise activation matrix, and a fixed-precursor slice (pink) is that precursor’s RT × IM activation image, built for every run. (b) The FFM pipeline for one precursor. Activation images of the reference run, target candidates and decoy candidates are aligned to the reference and log-scaled. The aligned images that carry an MS/MS identification (anchor, open circle) are merged into a consensus image, which is smoothed, denoised and segmented by watershed. The consensus segment (blue dotted outline) is applied to every aligned image. Match descriptors are computed for each candidate against the reference from the alignment (RT shift δ_RT_, IM shift δ_IM_ and template-matching score s_TM_, each with its Δ variant) and against the consensus within the segment (RT and IM profile correlation r_RT_, r_IM_; SIFT distance d_SIFT_; Zernike distance d_Z_); descriptor colors match the feature families in Figures 2 and 4. The descriptors of targets (T) and decoys (D) form a precursor-feature-match table, which Percolator scores to estimate the FDR of each transfer. The chromatogram in (a) is schematic; the images in (b) show one example precursor.

SWAPS-FFM first corrects each run’s RT and IM drift against a consensus axis fitted from precursors identified by MS/MS in several runs, and places every run’s image window on that axis (see Experimental Procedures), so that coordinates across runs become directly comparable. On these corrected coordinates in each run, SWAPS’ scan-wise activation step produces a two-dimensional RT × IM intensity distribution for each precursor ion (Figure 1a), termed activation images (14). For each precursor ion, FFM processes the activation images from all such runs together (Figure 1b). Some activation images carry a direct MS/MS identification, whose RT-IM coordinates are termed anchors. Among the runs contributing an anchor, the one with the highest-confidence identification provides a reference image that guides the resizing and alignment of the remaining images to correct for RT and IM offsets between images. FFM merges the aligned anchored images and their anchors into a single consensus image (Figure 1b) to obtain shifts at local image scale, then smooths and denoises it to increase the signal-to-noise ratio. FFM applies watershed segmentation to this consensus image to delineate candidate peak areas and keeps only segments that contain one or many anchors. These segments define which pixels are integrated for quantification in every run.

In conventional MBR, the peak in each acceptor run is compared against a single reference peak in a donor run using scalar descriptors of RT, m/z and IM differences. FFM instead compares the peak area defined by the same segment in each run against the reference image using alignment-derived features, and against the consensus image using image descriptors capturing morphological or context information (Figure 1b). To estimate the false discovery rate (FDR), FFM generates decoy activation images for every precursor-run combination and passes them through the same alignment and comparison pipeline. It compiles the resulting descriptors into a precursor-feature-match table of target and decoy entries, then passes this table to a scoring step that estimates an FDR for every candidate-run assignment lacking a direct identification (see Experimental Procedures).

This consensus-then-segment strategy lets FFM incorporate information unavailable to methods that compare each donor–acceptor pair in isolation. Its descriptor set spans image morphology, neighborhood context (including the presence and shape of co-eluting signal), and RT/IM proximity, so the resulting confidence estimate reflects physical similarity among real MS1 signals rather than a handful of independently derived scalar deviations.

### Improved missing-value recovery with FDR control

We carried out a two-stage benchmark to evaluate the FDR estimation and sensitivity of SWAPS-FFM. The benchmark used two sets of 10 runs, i.e., HeLa-only, and a proteome mixture of human (HeLa), yeast, and *E. coli* proteomes (HeLa+HYE). The first stage ran MBR across all 20 runs to optimize and evaluate FDR estimation. Any transfer of a yeast or *E. coli* identification onto a HeLa-only run is a ground-truth false positive, giving a direct measurement of transfer error independent of FFM’s own internal decoys, following the proteome mixture experiment design of Lim et al. (36). The second stage applied the resulting production configuration to the 10 HeLa-only runs, which is the more realistic setting for MBR, since replicate runs of the same sample are expected to be similar.

Before scoring or FDR control, we evaluated how well each match-quality descriptor (Experimental Procedures, Table 1) separates target from decoy matches on its own (Figure 2a, b). Alongside the RT and IM shifts analogous to conventional MBR scoring, FFM introduces direct signal-comparison descriptors spanning template matching, peak-profile correlation and local peak morphology (SIFT and Zernike moments). The descriptors introduced by FFM were among the most discriminative (Figure 2a, b). The template matching score ranked close to the top on HeLa+HYE (AUC 0.87, second only to its zero-shift discrepancy at 0.88) and was the strongest single descriptor on HeLa-only (AUC 0.95). The absolute scaled RT and IM shifts reached AUCs of 0.63 and 0.74 on HeLa+HYE and 0.89 and 0.91 on HeLa-only, while the profile correlations, SIFT, and Zernike descriptors ranged from 0.71 to 0.72 on HeLa+HYE and from 0.82 to 0.85 on HeLa-only. No single descriptor separated targets from decoys well enough by itself, so SWAPS-FFM combines all of them in the rescoring step evaluated next.

**Figure 2.**
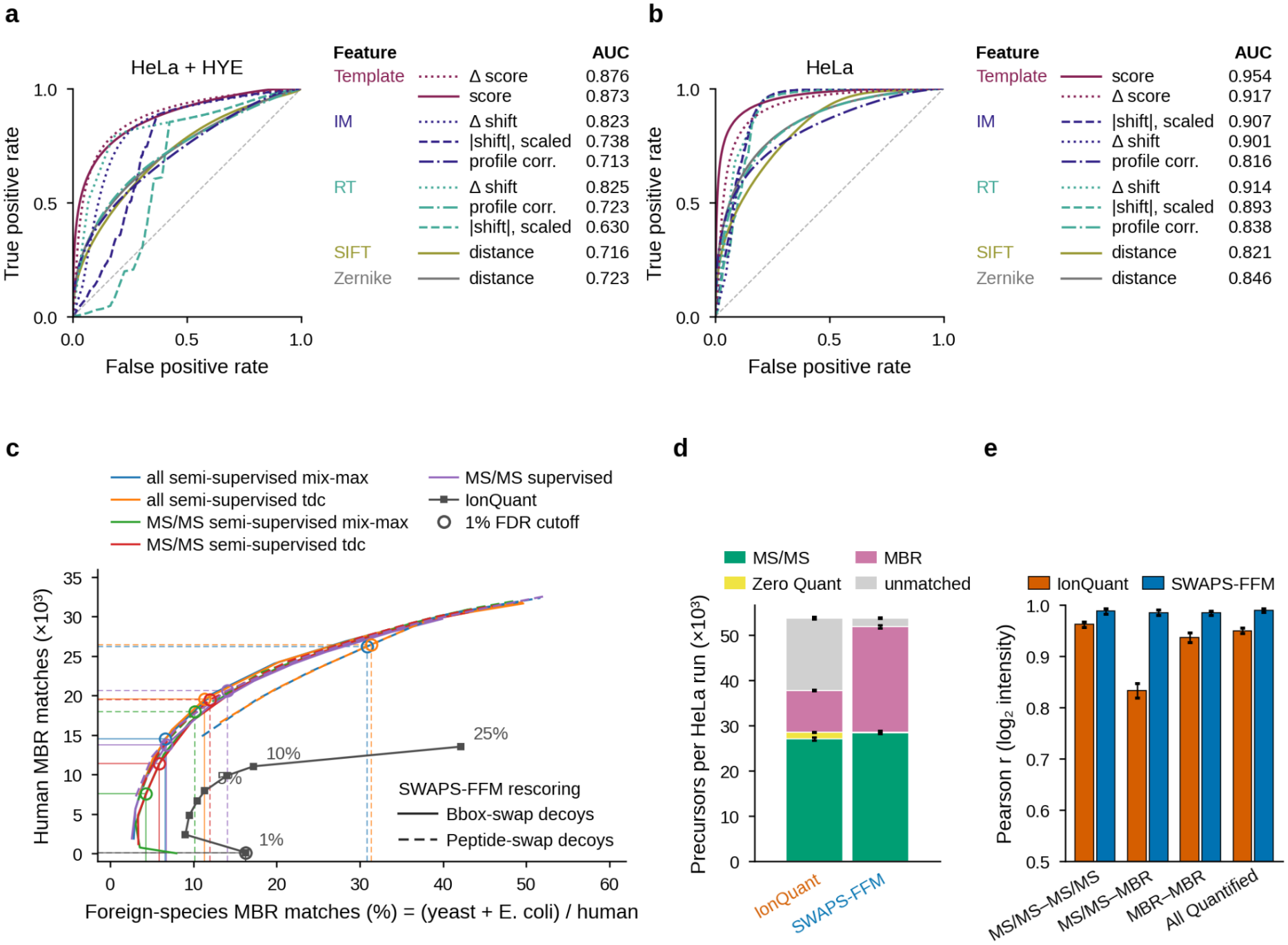
Benchmarking SWAPS-FFM FDR control and quantification performance on the HeLa+HYE (a, c) and HeLa-only (b, d, e) datasets. (a, b) Feature ROC curves for the HeLa+HYE (a) and HeLa-only (b) datasets showing the target–decoy discriminative power of each match-quality *descriptor* (bbox_swap decoys), grouped by feature family; the area under the curve (AUC) is given for each descriptor. (c) MBR sensitivity versus foreign species match rate for HeLa+HYE, comparing SWAPS-FFM scoring configurations (colors) under the bbox_swap (solid) and peptide_swap (dashed) decoy strategies against IonQuant. Each line traces a q-value cutoff sweep (SWAPS-FFM, 0.1–10%; IonQuant ion FDR, 1–25%), plotting the mean number of human MBR matches per HeLa run against the foreign species rate, (yeast + E. coli) / human, across the 10 HeLa runs. Circled points, with guide lines to both axes, mark the nominal 1% FDR threshold for each method. (d) Identification and MBR outcome counts (MS/MS, Zero Quant, MBR, unmatched) for IonQuant and SWAPS-FFM, shown as mean ± SD across 10 technical replicates. Zero Quant indicates identifications without quantification results. (e) Run-pairwise intensity correlation (Pearson r) of log₂-transformed intensities between technical replicates, stratified by the precursor ion’s identification and MBR outcomes in each run (MS/MS–MS/MS, MS/MS–MBR, MBR–MBR, and All Quantified); bars show mean ± SD over all 45 run pairs.

We next benchmarked two axes of the scoring pipeline on the HeLa+HYE dataset (Figure 2c). The first axis is how decoys are generated. The peptide_swap strategy replaces the entire activation image to simulate matching the wrong MS1 location, whereas bbox_swap splices a foreign signal only into the local bounding box to simulate a wrong signal at the right location. The second axis is the scoring configuration, which varies the training data, the learning mode, and the post-processing (see Experimental Procedures). The model is trained on all matches or only on MS/MS-confirmed matches, mirroring IonQuant’s type 1/2 design (7), in semi-supervised or supervised mode, and its output is post-processed by target-decoy competition or mix-max (30). Every combination of decoy strategy and scoring method recovered more human matches than IonQuant at any given foreign-species match rate, confirming that FFM’s descriptor set is broadly informative regardless of these choices. Nevertheless, the two decoy strategies in SWAPS-FFM diverged sharply in how closely they approximated the true error rate. With peptide_swap decoys, the observed foreign-species rate at nominal 1% FDR ranged from 10% to 31% across scoring methods. With bbox_swap decoys, it fell to 4%–11%, below IonQuant’s 16% at nominal 1% ion FDR, while substantially more human matches were recovered. Because bbox_swap decoys splice foreign signal locally within RT/IM proximity, they force the scoring model to discriminate on fine-grained morphological and neighborhood cues that separate a true transfer from a plausible local confounder rather than an unrelated region of MS1 space, yielding better FDR calibration. Among scoring methods, Percolator trained on the full candidate population (all_semisupervised) recovered the most human matches in both decoy-strategy benchmarks. Between its two post-processing variants, mix-max gave a lower, more conservative foreign-species rate than target-decoy competition at the same nominal threshold in both benchmarks. We repeated the HeLa+HYE benchmark with bbox_swap decoys on a 30-min microflow-LC timsTOF HT dataset of two HeLa runs and two HYE runs, one per mix. There, the scoring strategies performed similarly and all outperformed IonQuant (Figure S1). However, neither SWAPS-FFM nor IonQuant achieved strict FDR calibration, as the foreign-species rate at 1% reported FDR shows. This reflects the fundamental challenge of constructing synthetic decoys that faithfully capture the full nature of incorrect MS1 transfers, such as co-eluting isobaric interferences, shared isotope envelopes, or background noise fluctuations that mimic a true signal.

We therefore used bbox_swap decoys, Percolator trained on the full candidate population, and mix-max post-processing as the production configuration for every subsequent benchmark in this paper. On the HeLa-only benchmark, we classified every scored candidate-run assignment into MS/MS (directly identified and quantified), Zero Quant (identified by MS/MS but not quantified), MBR (quantified by transfer), or unmatched (Figure 2d). Averaged across the 10 HeLa runs, SWAPS-FFM quantified around 2.5 times as many transferred precursors as IonQuant. The resulting data completeness, i.e., the percentage of all candidate-run assignments that were not unmatched, was 96.4% for SWAPS-FFM versus 70.3% for IonQuant. Furthermore, because the HeLa runs are technical replicates, a correctly transferred and correctly integrated precursor should have the same intensity in both runs, whether quantified by MS/MS or by MBR. An incorrect transfer or a misintegrated peak should reduce that agreement. We tested this by correlating log2 intensities between all pairs of HeLa replicates, stratified by how each precursor was quantified in the two runs (Figure 2e). For IonQuant, MS/MS–MBR pairs showed clearly worse correlation than MS/MS–MS/MS pairs, with a mean Pearson r of 0.83 versus 0.96. For SWAPS-FFM, all match-type combinations correlated as well as MS/MS–MS/MS pairs, with a mean r between 0.984 and 0.988, even though it transferred considerably more precursors than IonQuant (Figure 2d).

SWAPS-FFM takes only identifications and raw files as input, so its transfer performance should not depend on which search engine provides the identifications. To test this, we repeated the HeLa+HYE and HeLa-only benchmarks with SWAPS-FFM seeded from MaxQuant(12) and Sage(15) searches (Figure S2). SWAPS-FFM performed comparably to the FragPipe-seeded runs. At 1% FDR, its foreign-species rate stayed in the low single digits (Figure S2a, d), and replicate correlation was uniformly high across all match-type combinations (Figure S2c, f). Absolute match numbers were lower because both search engines identified about half as many precursors per HeLa run as FragPipe. The search engines’ own MBR and LFQ results were less reliable. MaxQuant recovered a number of human matches within the range of the SWAPS-FFM scoring configurations, but at a several-fold higher foreign-species rate of 29% (Figure S2a), and its replicate correlation dropped for MBR–MBR pairs (Figure S2c). Sage’s foreign-species rate exceeded 50% across its whole q-value sweep (Figure S2d), and its replicate correlation was lower in every category, including MS/MS–MS/MS (Figure S2f).

### Maintained quantification accuracy with improved quantification depth

We benchmarked ion- and protein-level quantification accuracy and precision using the aforementioned human-yeast-*E. coli* (HYE) proteome mixture dataset. This dataset consists of mixtures A and B with expected log2(MixB/MixA) ratios of 0 for human, −1 for yeast, and +2 for *E. coli*, following the benchmark design established for label-free proteome quantification (37). Each mixture was measured in five technical replicates (Figure 3). Peak areas from FFM-transferred and directly identified precursors were reformatted and aggregated to the protein level using directLFQ (17) (see Experimental Procedures). An ion or protein was considered quantifiable only if it had nonzero intensity in at least three of the five replicates in both mixes.

**Figure 3.**
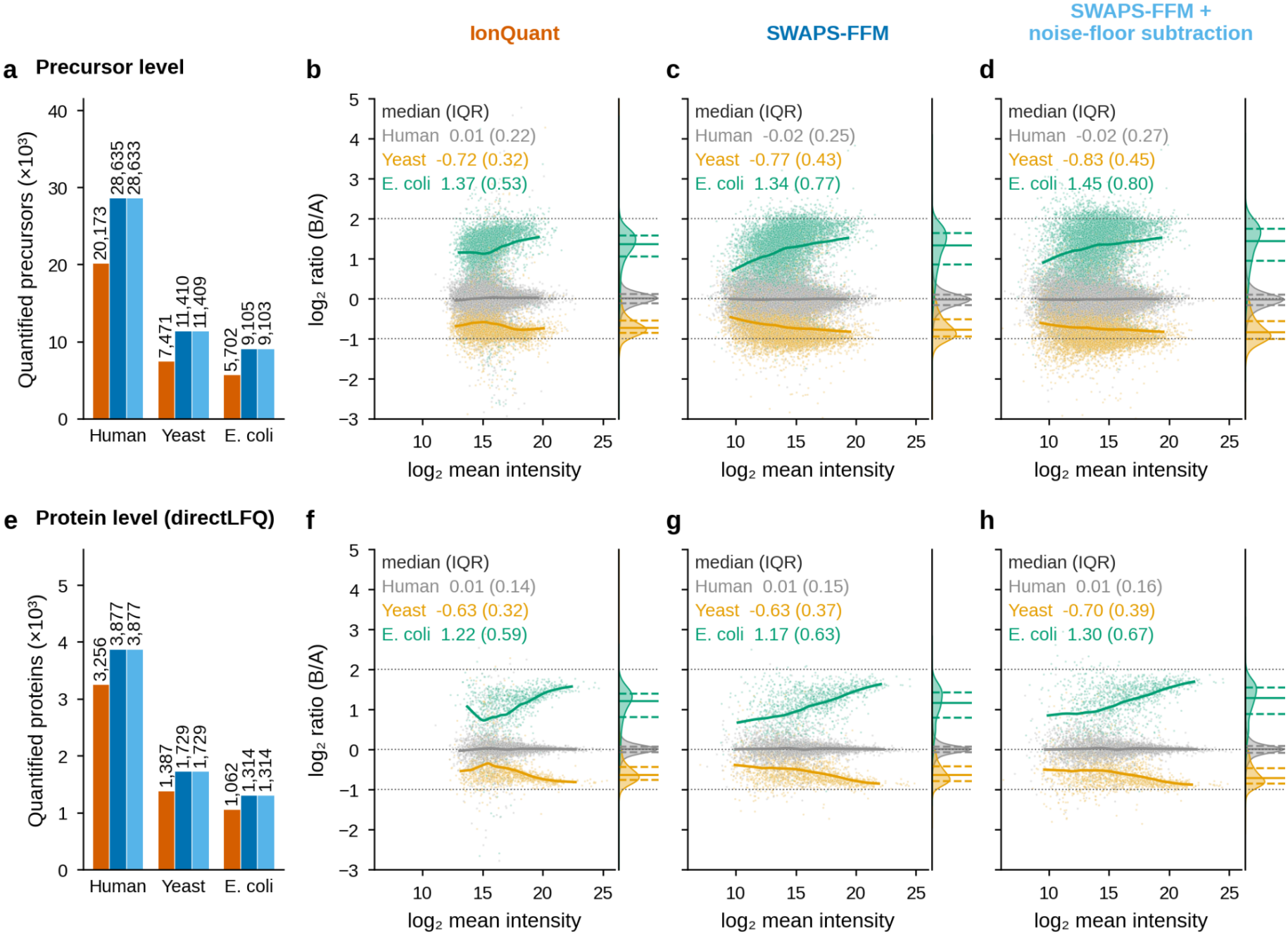
Species-ratio quantification accuracy and precision on the HYE benchmark. Two human–yeast–E. coli mixtures (HYE124 A and B, five runs each; expected log₂ B/A ratios of 0 for *human*, −1 for yeast and 2 for E. coli, dotted lines) were quantified by IonQuant and by SWAPS-FFM without and with noise-floor subtraction, at precursor level (a–d; raw intensities) and protein level (e–h; directLFQ). (a, e) Number of quantified precursors (a) and proteins (e) per species, colored by tool as in the column headers; an entry counts as quantified when it has nonzero intensity in at least three runs of each mixture. (b–d, f–h) log₂ ratio (median B / median A) versus log₂ mean intensity for IonQuant (b, f), SWAPS-FFM (c, g) and SWAPS-FFM with noise-floor subtraction (d, h). Solid lines show per-species LOWESS fits, drawn between the 1st and 99th intensity percentile of each species; the marginal density panels show the ratio distribution per species with its median (solid) and quartiles (dashed). The median and interquartile range (IQR) of the log₂ ratio per species are given in each panel.

Both tools quantified precursors from the same MSFragger search, so they started from the same pool of identified precursors and differ only in how missing values are filled by MBR. SWAPS-FFM quantified more precursors and proteins than IonQuant for all three species (Figure 3a,e): 47% more precursors (SWAPS-FFM 49,150 vs. IonQuant 33,346) and 21% more proteins (SWAPS-FFM 6,920 vs. IonQuant 5,705). This deeper quantification did not come at the expense of ratio accuracy. Human ratios stayed centered at the expected log2 ratio of 0 for both tools, and the yeast and *E. coli* median ratios were reasonably aligned between tools at both the precursor and protein level (Figure 3b, c, f, g). At the precursor level, the median log2 ratios were −0.72 for IonQuant and −0.77 for SWAPS-FFM for yeast and 1.37 and 1.34 for *E. coli*, and at the protein level −0.63 and −0.63 for yeast and 1.22 and 1.17 for *E. coli*. The additional precursors and proteins extend quantification toward lower intensities, with SWAPS-FFM’s ratio distributions reaching roughly 4 log2 units below IonQuant’s lowest quantified intensities (Figure 3b, c, f, g).

Across both tools, quantification accuracy for *E. coli* and yeast improved with intensity. A compression toward the null ratio at low abundance is more prominent in SWAPS-FFM (Figure 3c, g), consistent with what was previously described for defined-ratio proteome-mixture benchmarks of label-free quantification (38). This compression, however, occurs largely at low intensities where IonQuant quantifies almost no precursors, so it cannot be concluded that SWAPS-FFM compresses ratios more than IonQuant. There are two possible mechanisms behind such a trend. First, at a low signal-to-noise ratio, measured intensity is increasingly dominated by background and noise rather than true signal, pulling both mixes toward a similar apparent value and compressing their fold-change ratio toward 1 (ratio-compression). Second, a noisier activation image surface may cause watershed segmentation to fragment the true precursor peak into spurious sub-regions (over-segmentation). If the quantified region then increasingly reflects a shared noise floor rather than the full peak, this would compress the ratio by the same logic.

To correct for ratio compression, Skyline (39), OpenSWATH (40), Spectronaut (41), and IonQuant (7) subtract an estimated background from the quantification value, which was reported to be beneficial in an HYE benchmark (37). We incorporated a similar dataset-level background correction procedure. Across raw activation images, pooling non-zero pixels reveals a consistent bimodal distribution separating a low-intensity noise component from true precursor signal (Figure S3). Estimating this dataset-level noise floor via a two-component Gaussian mixture model and subtracting the area-scaled background from each quantified peak (see Experimental Procedures) improved fold-change accuracy for *E. coli* and yeast at both the precursor and protein levels, albeit with a slight decrease in precision as indicated by wider interquartile ranges (Figure 3d, h). At the precursor level, the median log2 ratio moved from 1.34 to 1.45 for *E. coli* and from −0.77 to −0.83 for yeast, and at the protein level from 1.17 to 1.30 and from −0.63 to −0.70, respectively.

The gain in quantification depth also held under more conventional acquisition conditions, with 5 µg HYE separated over a 30-minute microflow gradient (Figure S4). SWAPS-FFM quantified 21% more precursors (SWAPS-FFM 117,461 vs. IonQuant 97,104) and 7% more proteins (SWAPS-FFM 12,406 vs. IonQuant 11,642) than IonQuant, with gains for all three species (Figure S4a, e). Under this condition, SWAPS-FFM’s yeast and *E. coli* median ratios were closer to the expected values than IonQuant’s at both the precursor and protein level (Figure S4b, c, f, g), at −0.85 versus −0.78 for yeast and 1.69 versus 1.53 for *E. coli* at the precursor level and −0.79 versus −0.70 and 1.50 versus 1.44 at the protein level. As in the 5-minute dataset, noise-floor subtraction shifted the median precursor ratios closer to the expected values, to −0.95 for yeast and 1.91 for *E. coli*, at the cost of slightly wider ratio distributions (Figure S4d, h).

SWAPS-FFM seeded from MaxQuant and Sage searches (Figure S5, S6) showed the same ratio accuracy as when seeded from FragPipe, with yeast and *E. coli* median ratios close to the expected values in both cases. Seeded from MaxQuant, SWAPS-FFM quantified 11% more precursors (SWAPS-FFM 24,339 vs. MaxQuant 22,004) and 18% more proteins (SWAPS-FFM 4,594 vs. MaxQuant 3,892) than MaxQuant, with reasonably aligned median precursor ratios of −0.87 versus −0.86 for yeast and 1.53 versus 1.58 for *E. coli* (Figure S5). Seeded from Sage, SWAPS-FFM quantified 23% fewer precursors (SWAPS-FFM 17,200 vs. Sage 22,238) and 18% fewer proteins (SWAPS-FFM 3,736 vs. Sage 4,537) than Sage with its MBR results filtered at an LFQ q-value of 0.05, since the lowest Sage LFQ q-values are around 0.02. However, Sage’s ratios were strongly compressed toward zero and widely spread for all three species, with precursor-level median log2 ratios of −0.55 for yeast and 0.88 for *E. coli* and interquartile ranges of 0.84–1.57, compared with −0.85, 1.52 and 0.23–0.68 for SWAPS-FFM (Figure S6b, f).

### Reduced Transfer Confidence at Low Signal-to-Noise Ratio

We next asked how SWAPS-FFM behaves when the input amount is reduced, using a K562 digest dilution series (5 ng, 1 ng, 250 pg, 125 pg; 10 technical replicates each) acquired on a timsTOF Ultra AIP. At lower input, the signal becomes less dominant compared to the noise (Figure 4a), affecting the discriminative power of match-quality descriptors (Figurb 4b). At 5 ng, alignment-derived descriptors performed best, led by the template matching score (AUC 0.94) and RT/IM shifts (up to 0.92), whereas morphology descriptors were weaker (SIFT distance 0.78, Zernike distance 0.84; Table 1). As input amount decreased, the alignment-derived descriptors declined (template matching score 0.82, absolute scaled RT shift 0.68 at 125 pg), while SIFT distance, which captures local intensity gradients around the peak, rose to 0.84, on par with the best alignment-derived descriptor at 125 pg (Δ score, 0.84). The descriptors therefore complement each other across input amounts.

**Figure 4.**
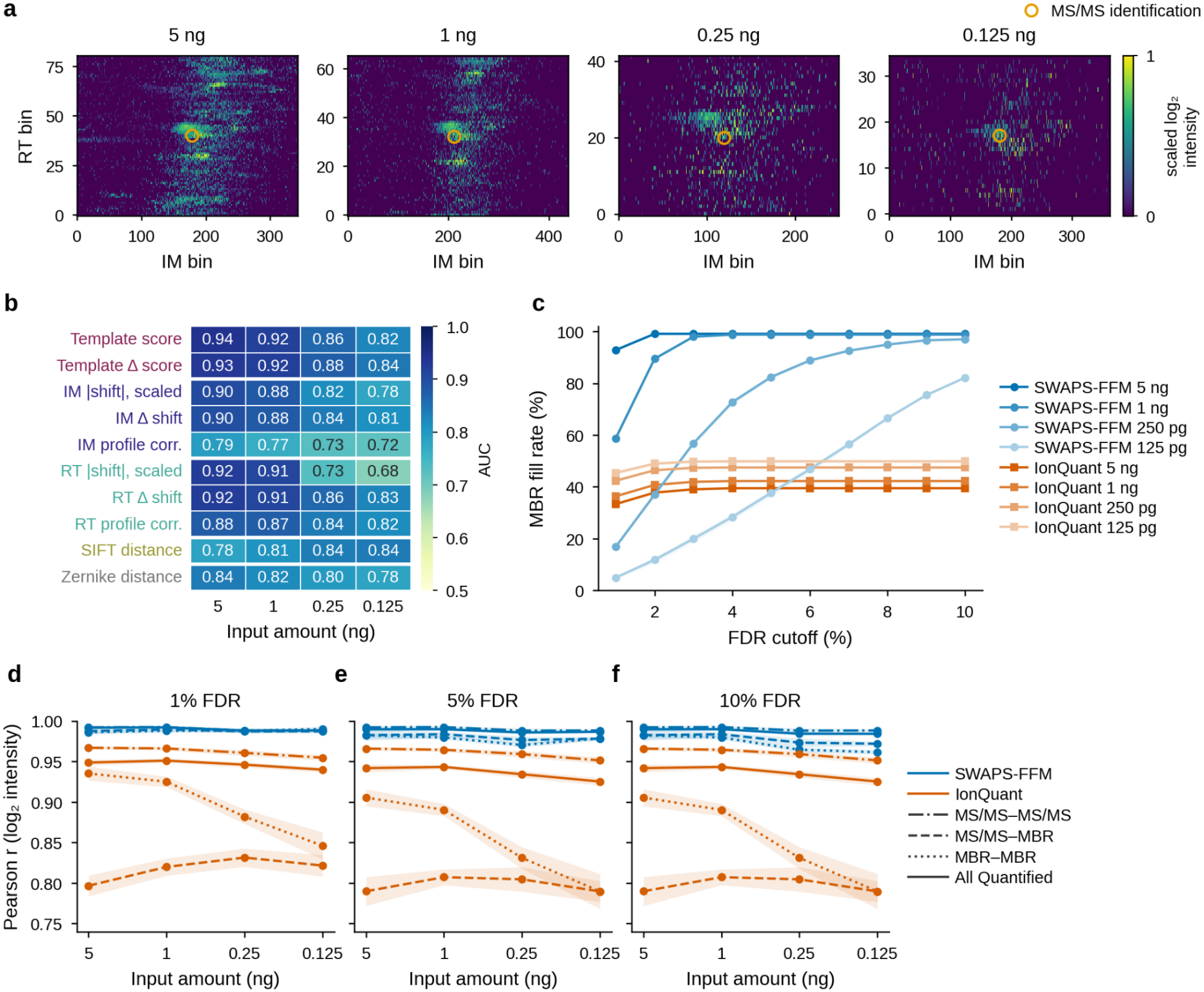
SWAPS-FFM performance across a K562 dilution series. K562 digest was injected at 5, 1, 0.25 and 0.125 ng (10 runs each, 5-min nanoflow ddaPASEF). (a) Aligned RT × IM image of an example precursor, SQACEPSEPEIEIK (2+), in the alignment reference run at 5, 1, 0.25 and 0.125 ng input. Intensities are log₂(1 + x), scaled to each image’s maximum. The open circle marks the position *of* the precursor’s MS/MS identification in that run. (b) Target–decoy discriminative power (AUC) of each match-quality descriptor per input amount, grouped by feature family. (c) MBR fill rate, the percentage of precursors without an MS/MS identification in a run that are quantified by MBR, as a function of the FDR cutoff (SWAPS-FFM q-value; IonQuant ion FDR, re-run per cutoff). Color denotes the tool and shade the input amount (darker, more input); lines show the mean and bands ± SD across the 10 runs. (d–f) Run-pairwise intensity correlation (Pearson r) of log₂-transformed intensities versus input amount, stratified by the precursor’s identification and MBR outcomes in each run (line style), with both tools filtered at 1% (d), 5% (e) and 10% (f) FDR; lines show the mean and bands ± SD across the 45 run pairs per input amount.

This decline in feature discriminative power translates directly into fewer transfers clearing FDR control. We show this by calculating the MBR fill rate, defined as the percentage of precursors lacking an MS/MS identification in a run that are quantified by MBR, at different FDR cutoffs (Figure 4c). At the nominal FDR = 0.01 cutoff, SWAPS-FFM’s mean per-run MBR fill rate fell from 93% (5 ng) to 59% (1 ng) to 17% (250 pg) to 5% (125 pg). In contrast, IonQuant’s fill rate shows an opposite trend with higher MBR fill rate at lower input amount. Additionally, the MBR fill rates also stayed comparatively flat across the same series with different FDR cutoff and, at the two lowest inputs, exceeded SWAPS-FFM’s at FDR cutoff of 0.01. When increasing the FDR cutoff, SWAPS-FFM overtook IonQuant’s 250 pg fill rate by FDR ≈ 0.03 and its 125 pg fill rate by FDR ≈ 0.07, reaching 95% (250 pg) and 67% (125 pg) by FDR = 0.08, versus IonQuant’s 40%–50% plateau reached at FDR ≈ 0.04.

However, the FDR benchmark results on HYE + HeLa datasets (Figure 2) indicate that FDR cutoffs are not necessarily directly comparable across tools due to various FDR estimation strategies. Therefore, we attempted to validate the correctness of the matches by quantifying the consistency of the quantification across technical replicate runs. IonQuant’s stability in match confidence at low input does not reflect stable match quality (Figure 4d–f). Stratified by match type, IonQuant’s MS/MS–MBR correlation sat in a ∼0.79–0.83 range at every input level and every FDR cutoff tested (0.01, 0.05, 0.1), well below its own MS/MS–MS/MS baseline. This is consistent with a previous benchmark on simulated data that showed a higher peak-matching error for MBR ions than for MS/MS ions despite an MBR FDR cutoff of 0.01 (42). Its MBR–MBR correlation additionally declined with decreasing input, from as high as ∼0.91–0.94 at 5 ng to ∼0.79–0.85 at 125 pg depending on the cutoff. SWAPS-FFM’s four match-type-pair correlations, by contrast, remained tightly clustered around 0.99 regardless of input level and only dropped slightly to 0.96 when FDR cutoffs were relaxed to 0.05 or 0.1. This gap is largely invisible in the pooled "All Quantified" correlation because directly identified MS/MS–MS/MS pairs dominate the quantified pool for both tools. The aggregate correlation masks a reliability problem concentrated specifically in IonQuant’s MBR-involving pairs, suggesting a higher ratio of incorrect matches or inaccurate quantification in samples with lower input amounts. The corresponding fill rates and replicate correlations for SWAPS-FFM seeded from MaxQuant and Sage searches are shown in Figure S7, and the per-run precursor outcomes for all three search engines in Figure S8.

To understand why fewer transfers cleared FDR control at low input, we related each MBR candidate’s acceptance at 1% FDR to the intensity of its matched peak (Figure S9). Acceptance rose with intensity at every input level, but the candidates themselves became fainter as the input decreased. The median log10 intensity of MBR candidates fell from 3.64 at 5 ng to 3.02 at 125 pg, while the intensity at which half of them passed rose from 2.28 to 4.10. At 250 pg and 125 pg, most candidates therefore fell below this intensity, and only 17% and 5% were accepted (Figure S9a, c). The faint precursor images are sparser and noisier, so target descriptors converge toward those of decoys (Figure 4a, Figure S9d). Faint matches that score like decoys are therefore withheld by design, and relaxing the cutoff recovers them at a higher expected false-transfer rate (Figure 4c).

IonQuant’s flat MBR fill rate and SWAPS-FFM’s more sensitive one likely stem from how each pipeline routes signal quality to its final score. IonQuant’s tracing step acts as a detection gate. A candidate is resampled, smoothed, and boundary/background-subtracted before scoring, so its five Linear Discriminant Analysis (LDA) scores are scalar summaries of an already-denoised trace. Noise therefore mainly determines whether a trace is found at all, and less how confidently it scores once found. SWAPS-FFM’s descriptors are instead computed directly on the alignment and morphology of the RT × IM activation image. Shot noise, which arises from discrete ions arriving at the detector and grows in relative terms at low ion abundance, therefore enters scoring continuously. A second factor lies in IonQuant’s decoy generation approach. IonQuant generates decoys by shifting the m/z of their targets, capped at +4 Th (7), and the number of decoys relative to targets shrank as input dropped. IonQuant’s logs over the dilution series show that this ratio fell from 68% (type 1) and 66% (type 2) at 5 ng to 45% and 43% at 125 pg (Figure S10). Over the same range, its calibrated score threshold for 1% ion FDR fell from 0.954 to 0.935. A thinning decoy population leaves the mixture model less evidence to constrain the incorrect-transfer component and relaxes its effective stringency, which could explain the lower intensity correlation of IonQuant matches at low input.

### Deeper Quantification Extends Region-Specific Protein Differential Abundance and Pathway Coverage in the Human Brain

To test whether the deeper quantification of SWAPS-FFM translates into biological readouts, we processed 41 single-shot ddaPASEF runs of human brain tissue (16), starting from the same MSFragger identifications for both tools. In the original study (16), these 41 peptide samples had been separated into 48 fractions each and measured separately. This fractionated reference dataset identified a median of 183,422 precursors and 11,079 proteins per sample by MS/MS, about five times as many precursors and more than twice as many proteins as IonQuant quantified per single-shot run, and was used to check transferred precursors and region-enriched proteins. SWAPS-FFM quantified 38% more precursors per run than IonQuant (median SWAPS-FFM 46,605 vs. IonQuant 33,713). MBR contributed a median of 10,659 precursors per run for SWAPS-FFM and 303 for IonQuant (Figure 5a). We used IonQuant’s default MBR tolerances and its default of the 10 top-correlated donor runs. Allowing matches from all runs further decreased the median MBR contribution to 12 precursors per run. To validate these transfers, we checked whether precursors quantified in a region only by MBR were identified by MS/MS in the fractionated reference data of the same region (16). Both tools’ MBR-only precursors were confirmed more often than the 78% of all precursors without an MS/MS identification in the region, in every region (SWAPS-FFM 88% of 147,595 MBR-only precursors vs. IonQuant 89% of 6,719; Figure 5a, lines). After protein quantification with directLFQ, SWAPS-FFM quantified 27% more proteins per run than IonQuant (median SWAPS-FFM 5,835 vs. IonQuant 4,601; Figure 5b). Replicate precision remained comparable between the tools (Figure S11). The median replicate CV was slightly higher for SWAPS-FFM at the precursor level (SWAPS-FFM 16.0% vs. IonQuant 15.1%) and slightly lower at the protein level (SWAPS-FFM 12.4% vs. IonQuant 12.6%). The median replicate correlation was slightly higher for SWAPS-FFM at both levels (precursor: SWAPS-FFM r=0.968 vs. IonQuant r=0.931; protein: SWAPS-FFM r=0.982 vs. IonQuant r=0.969).

**Figure 5.**
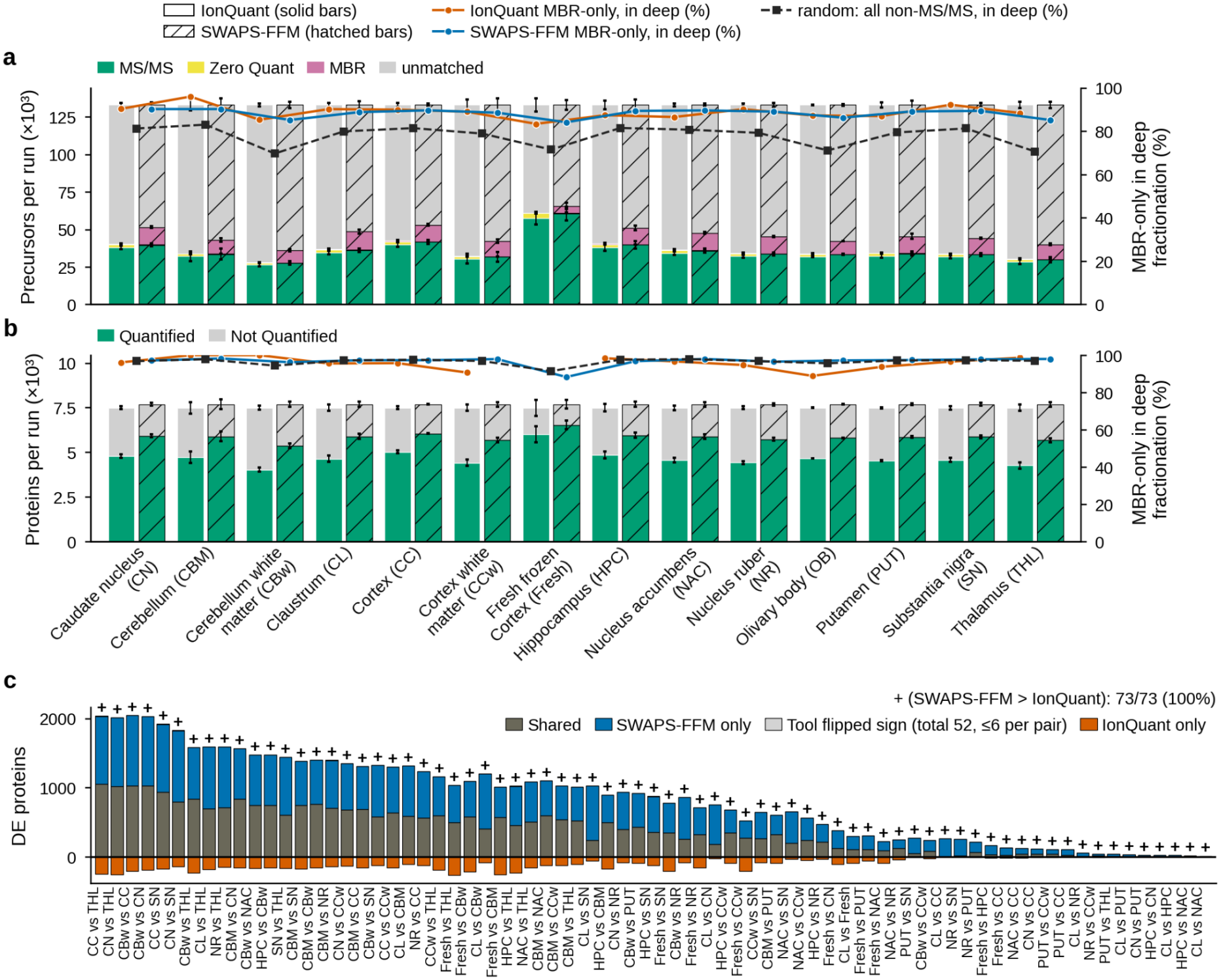
Quantification and differential expression analysis of human brain regions. Fourteen brain regions, including 13 FFPE regions and a fresh-frozen cortex sample (three replicates each, two for olivary body) were quantified by IonQuant (solid bars) and SWAPS-FFM with noise-floor subtraction (hatched bars). (a) Precursor quantification outcome per run (MS/MS, Zero Quant, MBR, unmatched), shown as mean ± SD across the replicates of each region. Lines (right axis) give the percentage of each tool’s MBR-only precursors that were identified by MS/MS in the same region’s fractionated reference search (48 fractions per sample). MBR-only precursors are quantified in at least one replicate of the region but MS/MS-identified in none. The dashed line is the random baseline, i.e. the same percentage for all precursors not MS/MS-identified in the region. (b) Protein quantification outcome per run (directLFQ; quantified or not), mean ± SD. Lines show the protein-level analog of (a). (c) Number of differentially expressed proteins per region pair shared by both tools, unique to SWAPS-FFM (up) or to IonQuant (down), or significant in both with opposite fold-change sign (tool *flipped* sign; 52 proteins in total, at most 6 per region pair). Region pairs are sorted by the total number of DE proteins; pairs with fewer than 10 are omitted, and + marks pairs where SWAPS-FFM reports more unique DE proteins than IonQuant.

We next asked whether this depth yields more proteins that distinguish brain regions. SWAPS-FFM provided enough quantified values for more proteins to be tested for differences between regions (SWAPS-FFM 6,282 vs. IonQuant 5,095 proteins). It also yielded more proteins whose abundance differed significantly between regions by one-way ANOVA at adjusted p<0.05, with 4,509 for SWAPS-FFM and 2,872 for IonQuant, corresponding to 72% and 56% of tested proteins. Pairwise comparisons between regions showed the same picture (Figure 5c). Summed over all region pairs, SWAPS-FFM detected 60,883 significant protein differences and IonQuant 35,779. To rule out that this difference merely reflects different FDR calibration in SWAPS-FFM and IonQuant, we reran IonQuant at MBR FDR cutoffs of 0.05 and 0.1, which gave on average 2,625 and 13,310 MBR ions per run. Although more precursors and proteins were quantified, fewer differentially abundant calls were made than at the 0.01 cutoff (29,397 at 0.05 and 22,106 at 0.1, versus 35,779 at 0.01). This suggests that many of the additional MBR ions at the higher cutoffs are incorrect and dilute the differential signal. SWAPS-FFM, in contrast, yielded both more MBR ions and more differentially abundant calls. This differentially abundant analysis involved 5,180 distinct proteins for SWAPS-FFM and 3,577 for IonQuant, with a median of 867 (SWAPS-FFM) vs. 489 (IonQuant) differentially abundant proteins per region pair. SWAPS-FFM reported more differentially abundant proteins unique to it than IonQuant in all 73 region pairs shown (Figure 5c). To test whether these additional calls stem from poorly calibrated tests, we shuffled region labels across samples. Both tools produced false positives at the nominal rate, and shuffled labels reproduced fewer than 0.2% of the real-label calls for either tool (Figure S12). Several proteins called region-enriched only by SWAPS-FFM are established regional markers that were also reported as region-enriched in the published analysis of the fractionated reference data (Table S1; Supplementary data in (16)). For example, in the caudate nucleus, the striatal-enriched phosphatase PTPN5 and DGKB were more abundant than in six and eight other regions, respectively, compared with one each for IonQuant. In the cerebellum, the granule-cell transcription factor NEUROD1, the calcium-binding protein SCGN and the Purkinje-cell glutamate receptor GRID2 were more abundant than in seven, nine and four other regions; IonQuant lacked enough quantified values to test any of the three.

We further examined how the additional region-specific proteins translate into pathway-level findings by testing over-representation of GO and KEGG terms across the 12 testable FFPE regions (see Experimental Procedures). Both tools found a similar number of enriched pathways, with 512 distinct terms for SWAPS-FFM and 494 for IonQuant enriched in one or more regions (927 and 875 region–term combinations, respectively). Of these combinations, 608 were enriched with both tools (Figure S13a, b). Among the tool-specific terms from either SWAPS-FFM or IonQuant, each shows a mixture of relevant brain function-related terms and less relevant terms regarding generic cell biology or blood cell function. Within the shared terms the significance was comparable, with a median −log10 FDR of 2.40 for SWAPS-FFM and 2.45 for IonQuant. The difference lay in how much of each pathway was covered. For the same term, SWAPS-FFM quantified more member proteins in 88% of cases and never fewer (Figure S13c), and identified more of them as region-specific in 82% of cases, against 3% for IonQuant (Figure S13d). The additional depth of SWAPS-FFM therefore refines the same core biology, with more of each pathway quantified and recognized as region-specific, and less value in adding new pathways or sharper enrichment. This is expected, because SWAPS-FFM adds identifications only within the cohort, and it adds no precursors beyond the MS/MS identification, which limits the discovery of biology that no run has identified.

### Computational Resources

We compared computational resource usage between SWAPS-FFM and IonQuant on the K562 dilution series introduced above, since sample input amount sets the size of the candidate precursor dictionary each tool must process and lets us observe how resource demand scales with problem size. For each input level, we measured the wall-clock time, CPU time, and peak memory of SWAPS-FFM’s complete pipeline, including all five FDR rescoring configurations, against IonQuant (Figure S14).

SWAPS-FFM’s image-based matching is markedly more compute-intensive than IonQuant’s scalar-descriptor matching. Wall-clock time was 1.9- to 3.4-fold longer for SWAPS-FFM across the four input levels, from 33 versus 13 min at 125 pg to 100 versus 32 min at 5 ng, and SWAPS-FFM kept 2.3- to 2.6-fold more CPU cores busy on average throughout its run. As a result, SWAPS-FFM consumed 4.4- to 8.4-fold more total CPU time than IonQuant at matched input levels. Peak memory (maximum resident set size) tracked sample input amount rather than a fixed multiple of IonQuant’s usage. At the two lowest input levels, SWAPS-FFM used less memory than IonQuant (21 vs. 45 GB at 125 pg) or about the same (32 vs. 32 GB at 250 pg); at the two highest input levels this reversed to 2.3-fold (1 ng) and 3.2-fold (5 ng) more memory for SWAPS-FFM. This pattern stems from the activation image size scaling with input amount (Figure 4a). At low input, MS1 features are smaller and generate correspondingly smaller activation images, whereas at high input, larger and more numerous features enlarge SWAPS-FFM’s memory footprint. In addition, activation images from all runs must be loaded into memory and processed together for each candidate ion.

## Discussion

SWAPS-FFM reframes match-between-runs from a comparison between an identification and an observed MS1 feature into a direct comparison between two observed MS1 features, one confirmed by MS/MS identification and one not. This design lets FFM exploit spatial information inaccessible to identification-to-feature scoring, including feature morphology and local neighborhood context, to discriminate correct matches from incorrect ones. The resulting gain in sensitivity is substantial. SWAPS-FFM achieves up to 96.4% data completeness in ddaPASEF under FDR control, closing much of the completeness gap with more deterministic acquisition strategies such as diaPASEF. On the HYE benchmark, SWAPS-FFM also quantifies substantially more ions and proteins than IonQuant while maintaining aligned quantification accuracy between the two tools. Reducing the sample input amount lowers the signal-to-noise ratio and sharply reduces the number of matches clearing a fixed FDR cutoff. Even at a relaxed cutoff, however, SWAPS-FFM’s transferred quantifications remain more consistent across technical replicates than IonQuant’s at a stricter cutoff, indicating that SWAPS-FFM’s advantage extends to low-input conditions as well.

Several limitations highlight promising directions for future work. First, quantification accuracy at low abundance remains challenging due to background interference and suboptimal peak boundary definition. More sophisticated background noise modeling and refined peak segmentation could extend accurate quantification to lower abundance regimes. Second, transfer confidence reporting requires better-calibrated FDR estimates. In the HeLa+HYE benchmark, the foreign-species rate at a nominal 1% FDR exceeded 1% for all evaluated tools, reaching 16% for IonQuant and 4%–31% for SWAPS-FFM, depending strongly on the decoy generation strategy. Developing decoy generation methods that more faithfully model true false-transfer mechanisms will ensure that reported FDRs accurately reflect true error rates.

The core concept of SWAPS-FFM, reframing MBR as an image-matching problem to integrate morphological and contextual features, is not restricted to PASEF measurements. A similar framework can be applied across retention time and m/z dimensions, even without signal deconvolution. By incorporating local neighborhood context, SWAPS-FFM enhances transfer reliability within dense precursor populations, enabling high data completeness also in high-throughput acquisitions with short LC gradients. Furthermore, its superior performance on heterogeneous datasets, such as the HeLa+HYE mixture and human brain region samples, suggests that strict run-similarity requirements in MBR workflows can be relaxed. By transitioning MBR from matching identifications to MS1 signals to directly comparing MS1 signals, SWAPS-FFM establishes a robust path toward deeper and more complete quantitative proteomics.

## Data Availability

The mass spectrometry proteomics data as well as all search engine and SWAPS-FFM output have been deposited to the ProteomeXchange Consortium via the PRIDE(43) partner repository with the dataset identifiers PXD088989 (benchmark datasets) and PXD088990 (brain region dataset). Both include the raw files, the FragPipe/IonQuant, MaxQuant and Sage search results, and the SWAPS-FFM results with the configuration files needed to regenerate them. The deep-fractionated brain region data used to validate MBR transfers were deposited previously (PXD041928)(16). SWAPS-FFM and all scripts used to generate the analysis and figures is available at https://github.com/wilhelm-lab/SWAPS.

## Author Contributions

Zixuan Xiao: Conceptualization, Methodology, Software, Formal analysis, Validation, Visualization, Writing – original draft, Writing – review & editing.

Stephanie Kaspar-Schönefeld: Data acquisition, Writing – review & editing.

Philipp Strohmidel: Data acquisition, Writing – review & editing.

Katharina Joham: Software.

Johanna Tüshaus: Data acquisition, Writing – review & editing.

Bernhard Kuster: Supervision, Funding acquisition, Resources.

Mathias Wilhelm: Conceptualization, Methodology, Supervision, Funding acquisition, Project administration, Writing – review & editing

## Supporting information

Detailed algorithm workflow

## Acknowledgments

We thank all members of the Wilhelm lab for fruitful discussions and infrastructure maintenance that enabled the development and analysis of this work.

## Declaration of generative AI and AI-assisted technologies in the manuscript preparation process

During the preparation of this work, the author(s) used Claude and Gemini to generate figures from data, improve readability, condense text, and check formatting compliance. After using this tool/service, the author(s) reviewed and edited the content as needed and take(s) full responsibility for the content of the published article.

## Abbreviations

AUC: area under the curve
CV: coefficient of variation
DDA: data-dependent acquisition
ddaPASEF: data-dependent acquisition parallel accumulation–serial fragmentation
diaPASEF: data-independent acquisition parallel accumulation–serial fragmentation
FDR: false discovery rate
FFM: Feature-Feature Match
FFPE: formalin-fixed paraffin-embedded
GMM: Gaussian mixture model
GO: Gene Ontology
HYE: human–yeast–*E. coli*
IM: ion mobility
IQR: interquartile range
KEGG: Kyoto Encyclopedia of Genes and Genomes
LC-MS/MS: liquid chromatography–tandem mass spectrometry
LDA: linear discriminant analysis
LFQ: label-free quantification
MBR: match-between-runs
NCC: normalized cross-correlation
PSM: peptide-spectrum match
RT: retention time
SIFT: scale-invariant feature transform
SWAPS: Scan-Wise Activation and Peak Selection
TIMS: trapped ion mobility spectrometry

