## Supplementary figures for "SWAPS-FFM: Feature Morphology and Context-Aware Image-based Match-Between-Runs for Deep and Consistent MS1 Quantification in ddaPASEF"

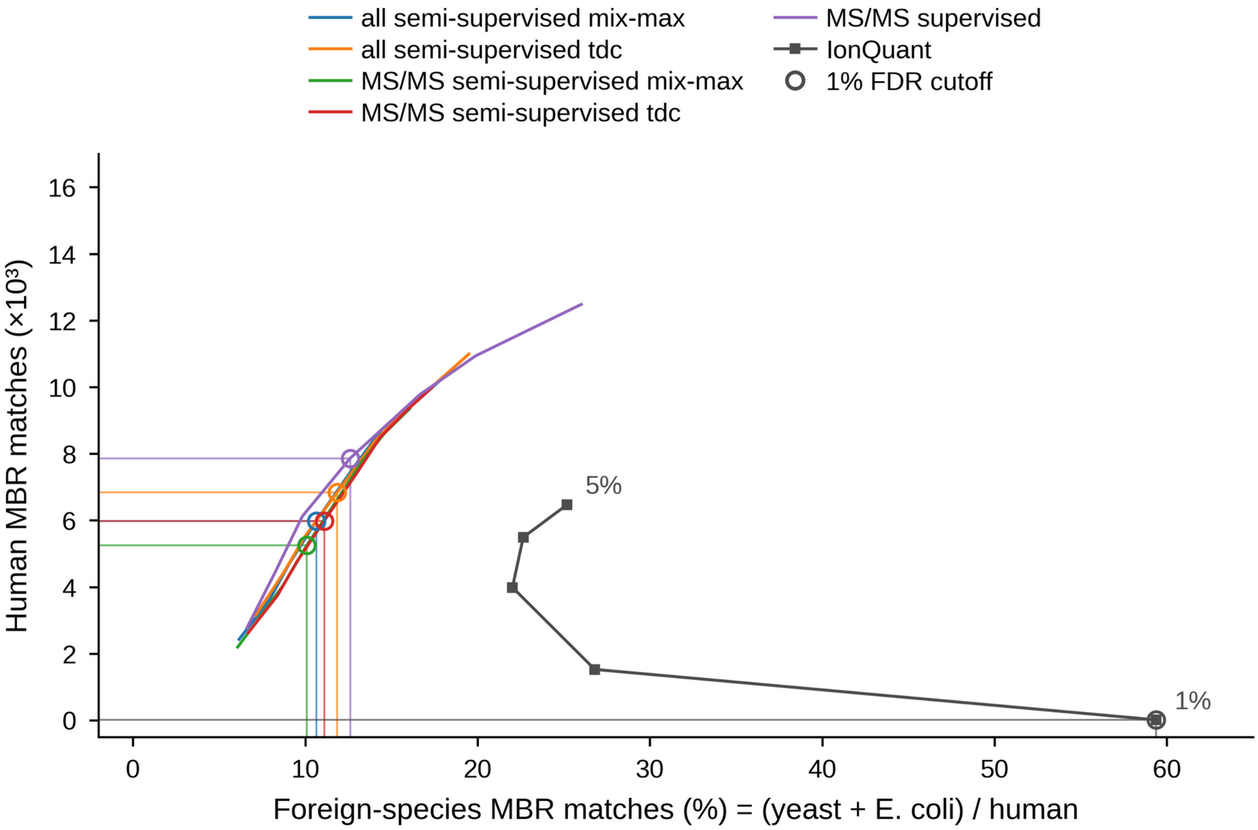


**Figure S1. FDR control on the 30-min microflow HeLa+HYE benchmark.**

MBR sensitivity versus foreign species match rate for the HeLa+HYE dataset acquired with 30-min microflow gradients (two HeLa runs; 5 µg), comparing SWAPS-FFM scoring configurations (colors; bbox_swap decoys) against IonQuant, as in Figure 2c. Each line traces a q-value cutoff sweep (SWAPS-FFM, 0.1–5%; IonQuant ion FDR, 1–5%), plotting the mean number of human MBR matches per HeLa run against the foreign species rate, (yeast + E. coli) / human. Circled points, with guide lines to both axes, mark the nominal 1% FDR threshold for each method.

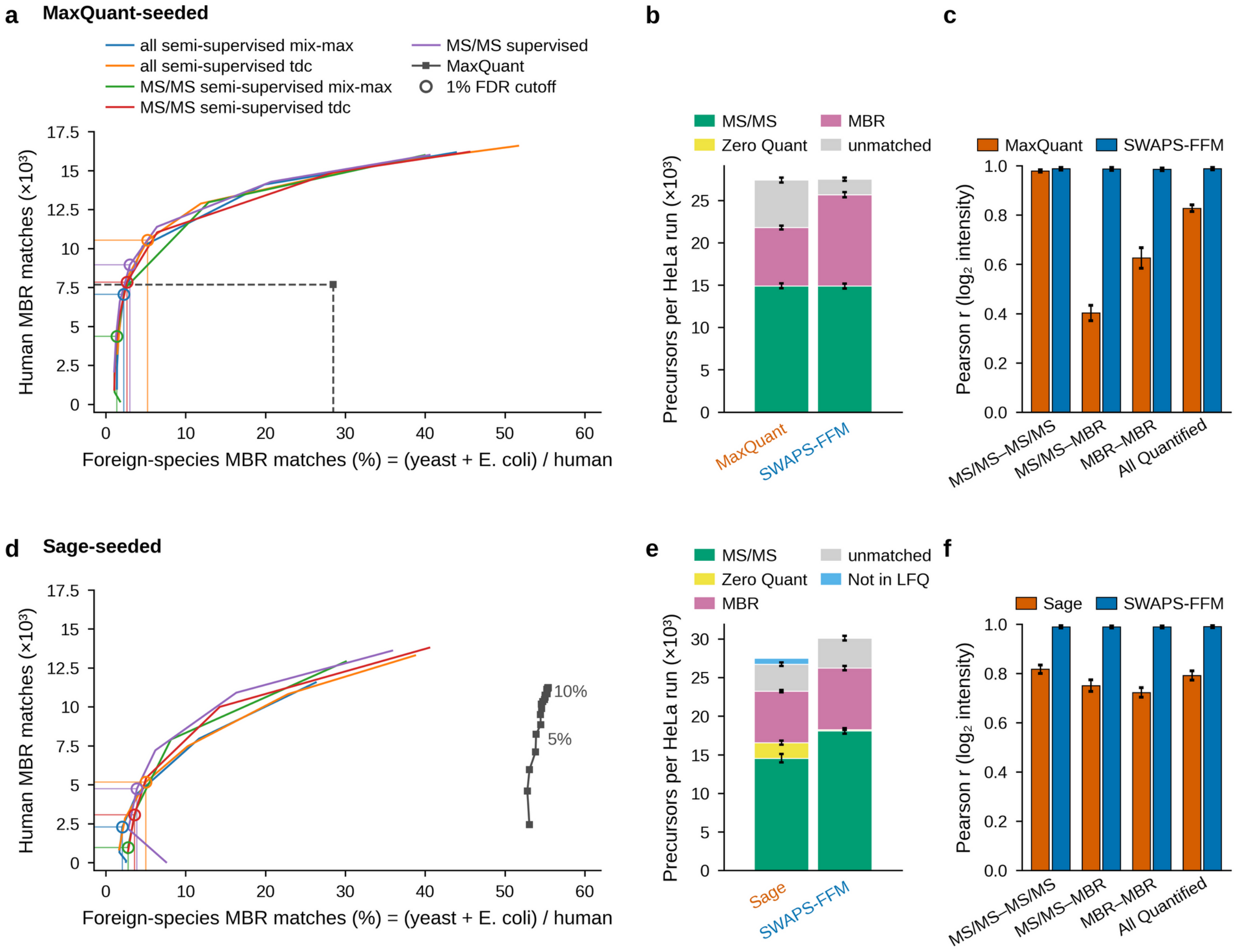


**Figure S2. FDR control and quantification with SWAPS-FFM seeded by MaxQuant and Sage.**

As Figure 2c–e, for SWAPS-FFM runs built from MaxQuant (match between runs enabled; a–c) and Sage (d–f) searches instead of FragPipe, each compared with the search engine it was seeded from. (a, d) MBR sensitivity versus foreign species match rate on the 5-min nanoflow HeLa+HYE dataset for all SWAPS-FFM scoring configurations (colors; bbox_swap decoys), plotting the mean number of human MBR matches per HeLa run against the foreign species rate, (yeast + E. coli) / human, along a q-value cutoff sweep (SWAPS-FFM, 0.1–10%; Sage, its LFQ q-value). MaxQuant, which applies no FDR control to its MBR transfers, reports a single result, shown as one point with guide lines to both axes. Circled points mark the nominal 1% FDR threshold for each SWAPS-FFM configuration. (b, e) Identification and MBR outcome counts (MS/MS, Zero Quant, MBR, unmatched) on the HeLa-only dataset, shown as mean ± SD across 10 technical replicates; Not in LFQ (Sage only) marks dictionary precursors absent from Sage's LFQ table. (c, f) Run-pairwise intensity correlation (Pearson r) of $\log_2$-transformed intensities between the HeLa replicates, stratified by the precursor's identification and MBR outcomes in each run; bars show mean ± SD over all 45 run pairs. In (e, f), sage MBR quantifications are filtered at an LFQ q-value ≤ 0.05; Sage identifications are filtered at 1% spectrum, peptide and protein q-value. The sweep in (d) varies the LFQ q-value instead.

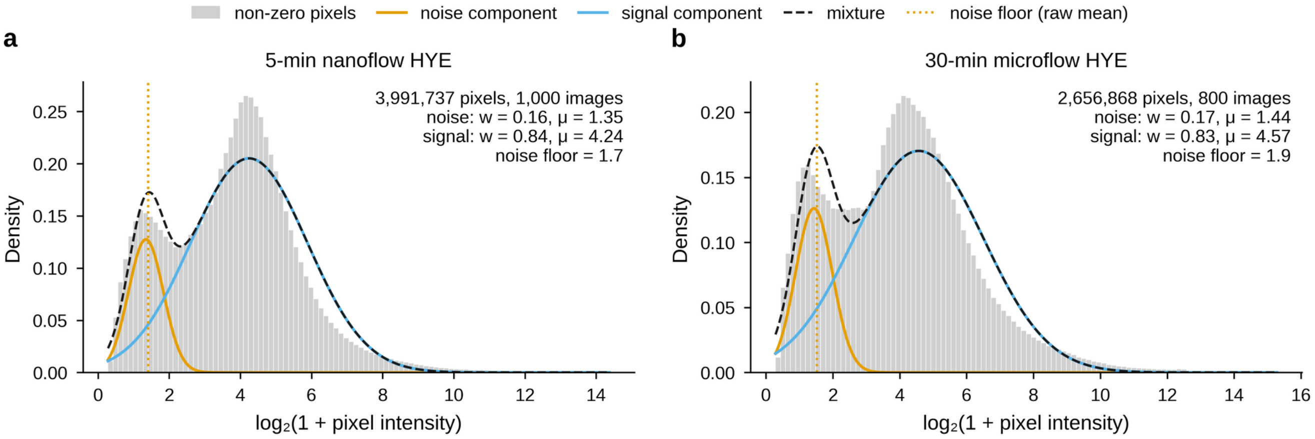


**Figure S3. Estimation of the dataset-level noise floor for noise-floor subtraction.**

For each dataset, all non-zero pixels of the RT × IM activation images of 100 randomly sampled precursors were pooled across all runs (5-min nanoflow HYE, 4.0 million pixels from 1,000 images (a); 30-min microflow HYE, 2.7 million pixels from 800 images (b)). A two-component Gaussian mixture was fitted to the $\log_2(1 + \text{intensity})$ distribution of these pixels (gray), with each component initialized at one of the two modes of the histogram. The low-intensity (noise) component (orange) accounts for 16% (a) and 17% (b) of the pixels, the high-intensity (signal) component (blue) for the rest; the dashed line shows the fitted mixture. The noise floor (dotted line) is the responsibility-weighted mean raw intensity of the noise component (1.7 (a) and 1.9 (b)). It is subtracted, scaled by peak area, from each precursor intensity in the noise-floor-subtracted SWAPS-FFM results.

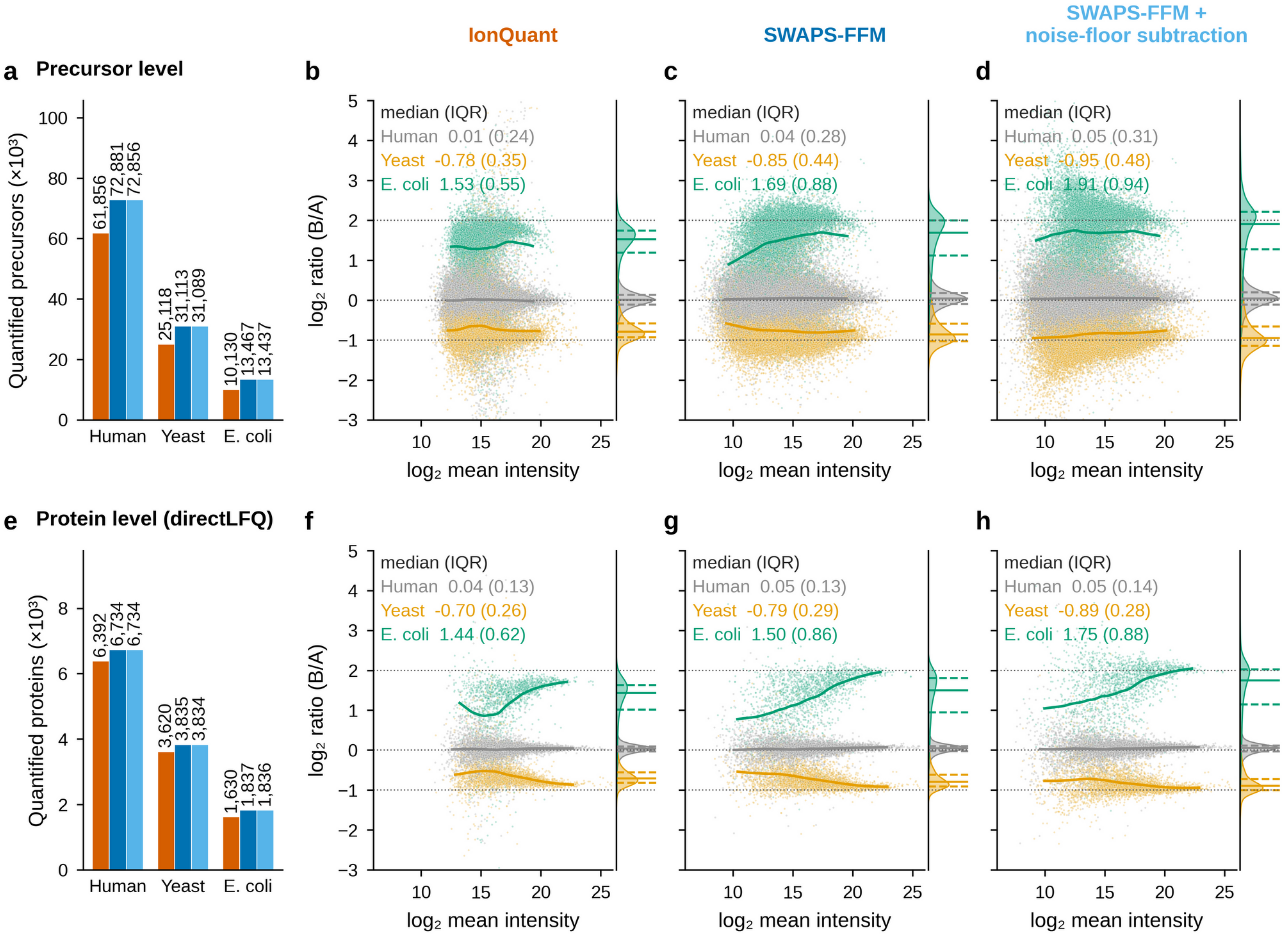


**Figure S4. Species-ratio quantification on the 30-min microflow HYE benchmark.**

As Figure 3, for two human–yeast–E. coli mixtures acquired with 30-min microflow gradients (MixA and MixB, four runs each, 5 µg; expected $\log_2$ B/A ratios of 0 for human, −1 for yeast and 2 for E. coli, dotted lines), quantified by IonQuant and by SWAPS-FFM without and with noise-floor subtraction at precursor level (a–d; raw intensities) and protein level (e–h; directLFQ). (a, e) Number of quantified precursors and proteins per species, colored by tool as in the column headers; an entry counts as quantified when it has nonzero intensity in at least two runs of each mixture. (b–d, f–h) $\log_2$ ratio (median B / median A) versus $\log_2$ mean intensity, with per-species LOWESS fits (solid lines, drawn between the 1st and 99th intensity percentile of each species) and marginal ratio densities with median (solid) and quartiles (dashed); the median and interquartile range (IQR) of the $\log_2$ ratio per species are given in each panel.

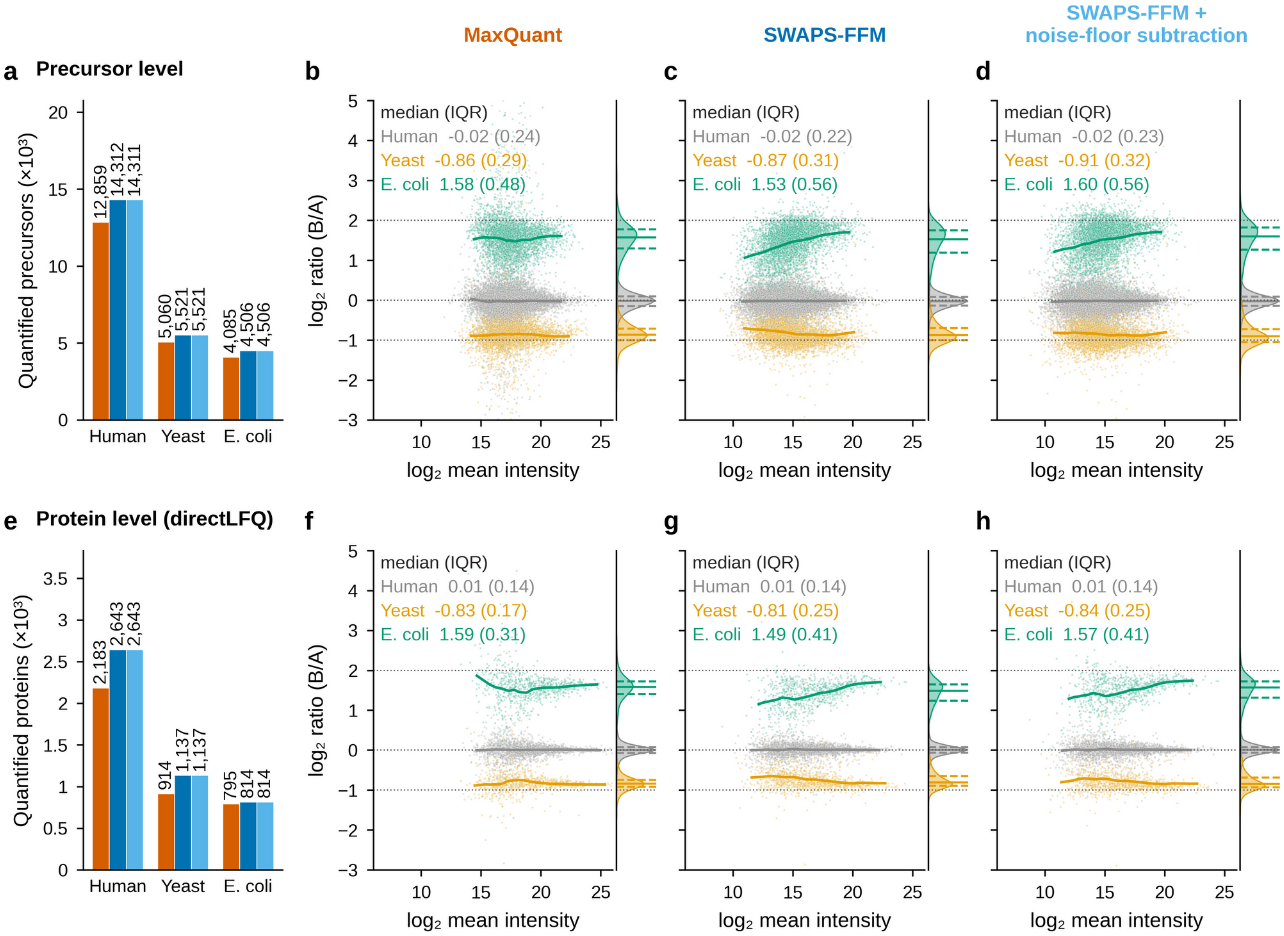


**Figure S5. Species-ratio quantification with SWAPS-FFM seeded by MaxQuant.**

As Figure 3, for the 5-min nanoflow HYE benchmark (HYE124 A and B, five runs each) with SWAPS-FFM built from a MaxQuant search (match between runs enabled) and compared with MaxQuant's own quantification, at precursor level (a–d; raw intensities) and protein level (e–h; directLFQ). Expected $\log_2$ B/A ratios are 0 for human, −1 for yeast and 2 for E. coli (dotted lines). (a, e) Number of quantified precursors and proteins per species, colored by tool as in the column headers; an entry counts as quantified when it has nonzero intensity in at least three runs of each mixture. (b–d, f–h) $\log_2$ ratio (median B / median A) versus $\log_2$ mean intensity for MaxQuant (b, f), SWAPS-FFM (c, g) and SWAPS-FFM with noise-floor subtraction (d, h), with per-species LOWESS fits (drawn between the 1st and 99th intensity percentile of each species) and marginal ratio densities (median, solid; quartiles, dashed); the median and IQR of the $\log_2$ ratio per species are given in each panel.

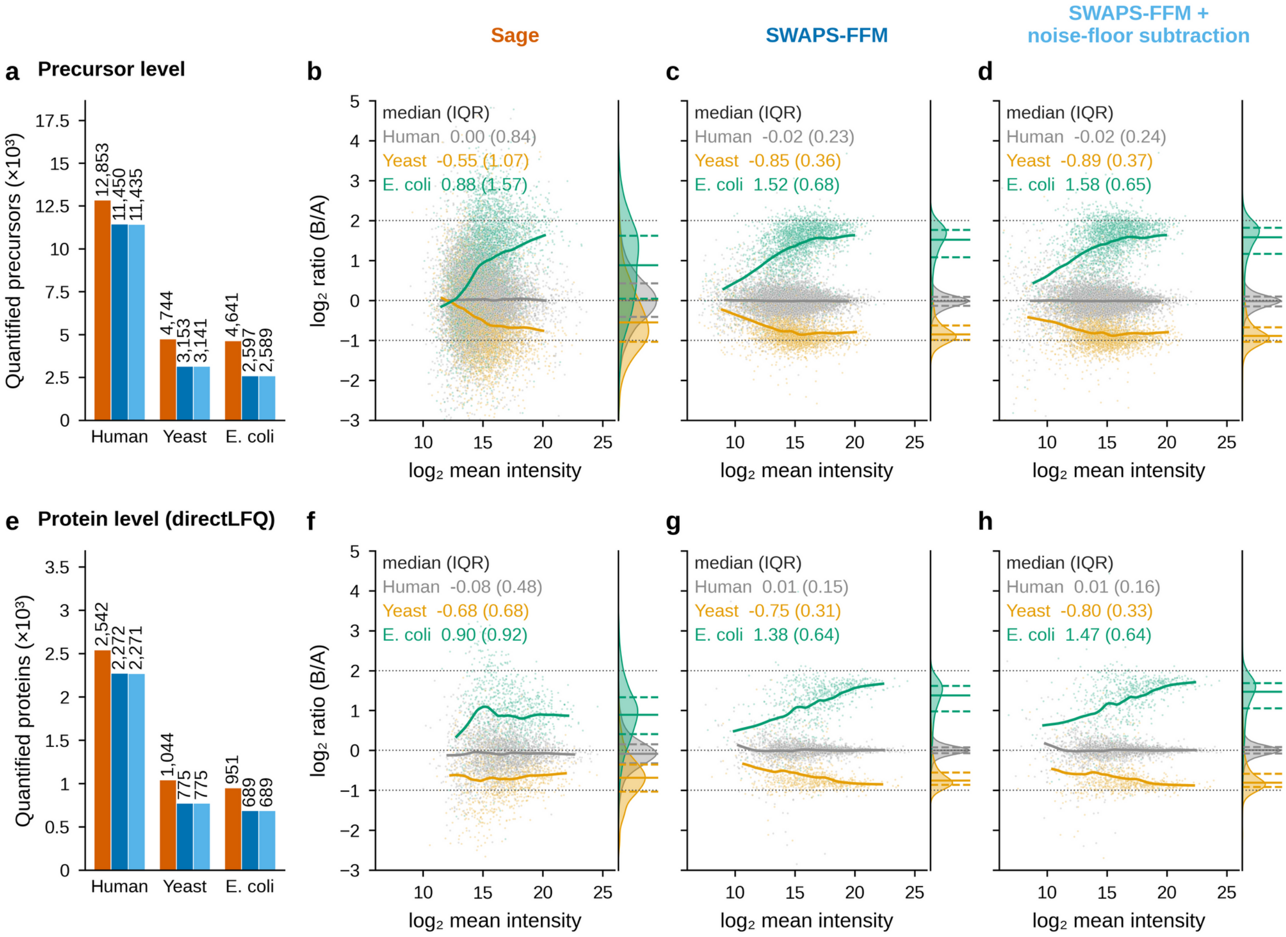


**Figure S6. Species-ratio quantification with SWAPS-FFM seeded by Sage.**

As Figure S5, with SWAPS-FFM built from a Sage search and compared with Sage's label-free quantification (b, f). Sage MBR quantifications are filtered at an LFQ q-value $\leq 0.05$; Sage identifications are filtered at 1% spectrum, peptide and protein q-value.

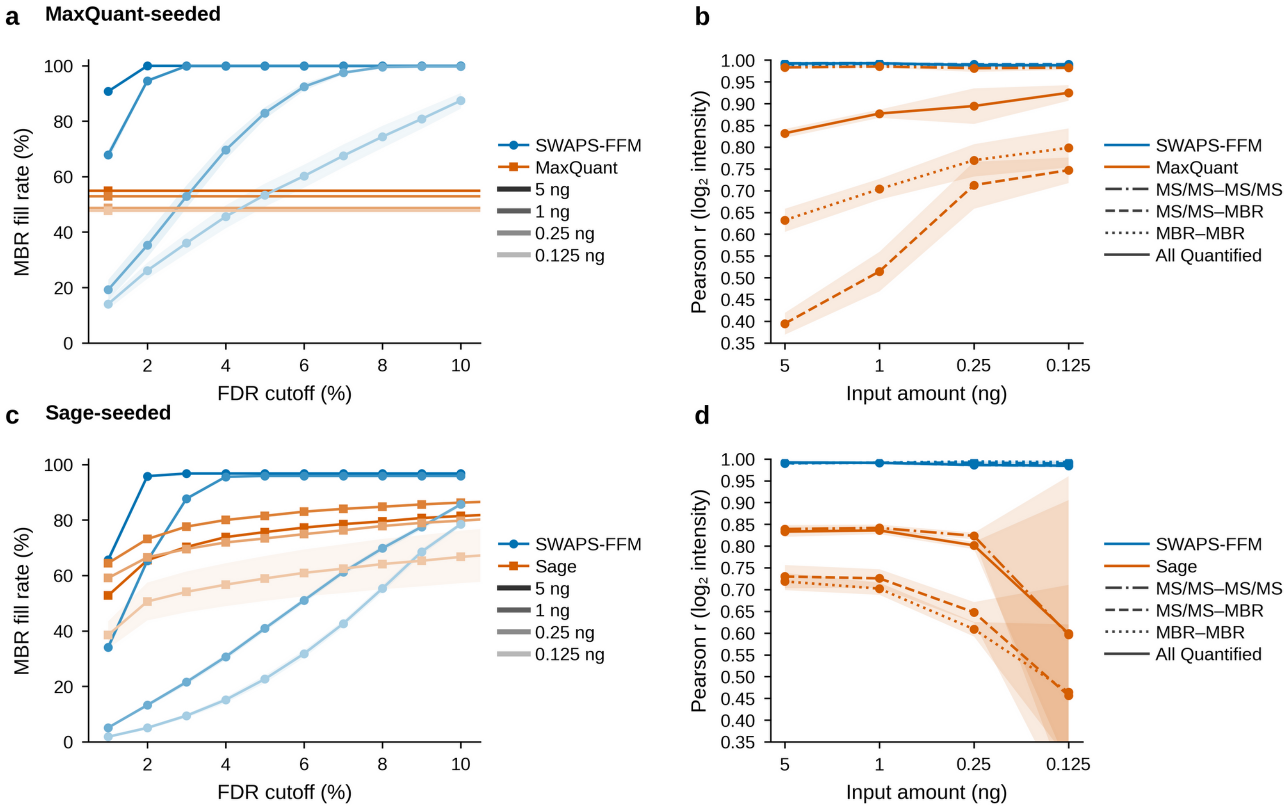


**Figure S7. K562 dilution series with SWAPS-FFM seeded by MaxQuant and Sage.**

As Figure 4c, d, for SWAPS-FFM runs built from MaxQuant (match between runs enabled; a, b) and Sage (c, d) searches instead of FragPipe, compared with the respective search engine. (a, c) MBR fill rate, the percentage of precursors without an MS/MS identification in a run that are quantified by MBR, as a function of the FDR cutoff (SWAPS-FFM q-value; Sage LFQ q-value). MaxQuant reports a single result at 1% FDR, shown as a horizontal line. Color denotes the tool and shade the input amount (darker, more input); lines show the mean and bands ± SD across the 10 runs per input amount. (b, d) Run-pairwise intensity correlation (Pearson r) of $\log_2$-transformed intensities versus input amount at 1% FDR, stratified by the precursor's identification and MBR outcomes in each run (line style); lines show the mean and bands ± SD across the 45 run pairs per input amount. In (d), sage MBR quantifications are filtered at an LFQ q-value $\leq 0.05$; Sage identifications are filtered at 1% spectrum, peptide and protein q-value. The fill-rate sweep in (c) varies the LFQ q-value instead.

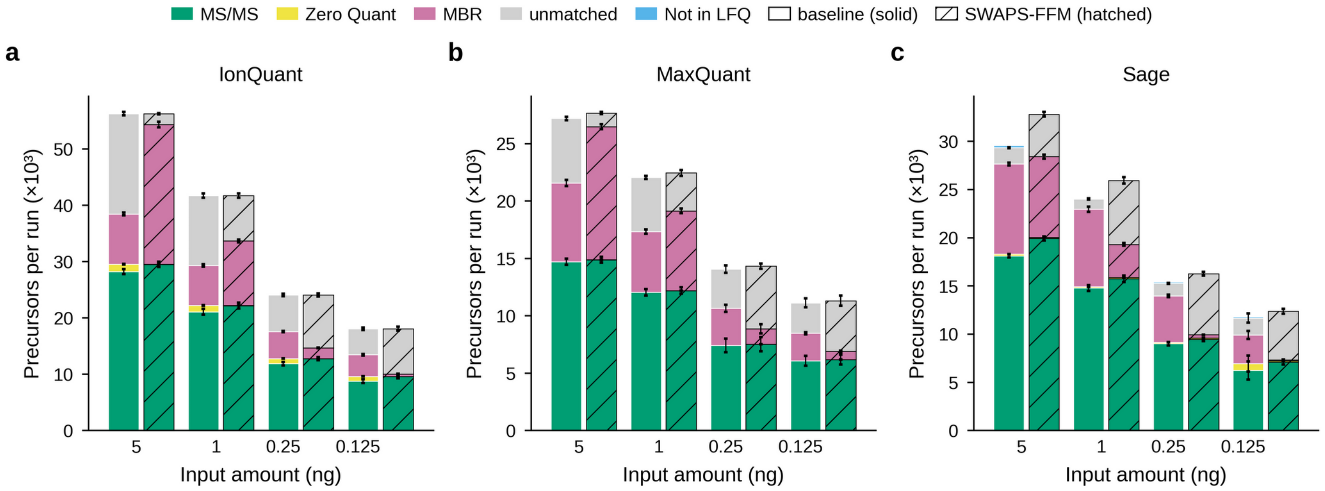


**Figure S8. Identification and MBR outcomes across the K562 dilution series.**

Precursor outcome counts per run (MS/MS, Zero Quant, MBR, unmatched) at each input amount for IonQuant (a), MaxQuant (b) and Sage (c) (solid bars) and the SWAPS-FFM run seeded by the same search (hatched bars), both at 1% FDR; bars show the mean and error bars ± SD across the 10 runs per input amount. Zero Quant indicates identifications without quantification results; Not in LFQ (Sage only) marks dictionary precursors absent from Sage's LFQ table. For Sage, sage MBR quantifications are filtered at an LFQ q-value $\leq 0.05$; Sage identifications are filtered at 1% spectrum, peptide and protein q-value.

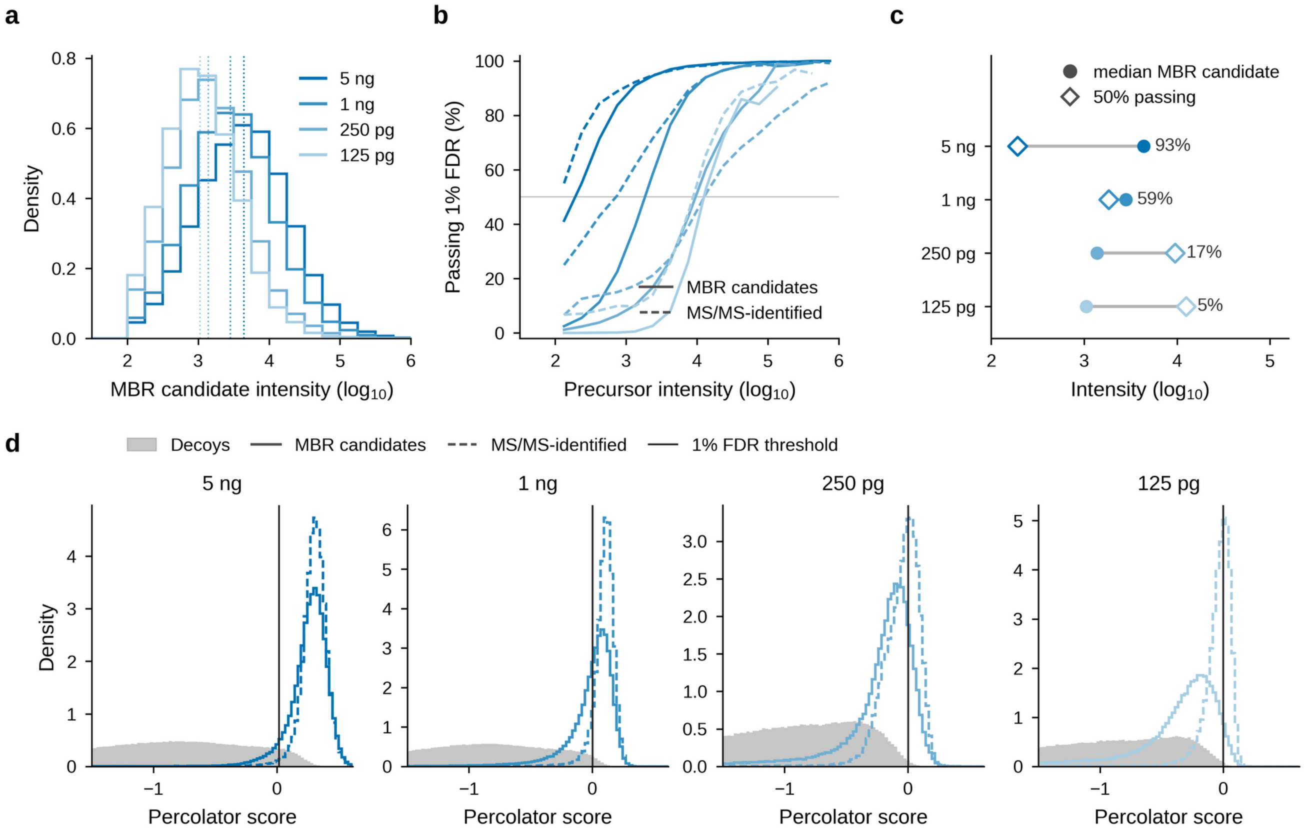



**Figure S9. Intensity dependence of MBR acceptance across the K562 dilution series.**

Precursor–run combinations of the K562 dilution series (5 ng, 1 ng, 250 pg and 125 pg; 10 runs each) scored by Percolator (bbox_swap decoys, all targets for training, mix-max post-processing) were pooled across the 10 runs of each input amount and split into MBR candidates, without an MS/MS identification in that run (n=264,982, 192,834, 109,616 and 81,036), and MS/MS-identified precursors (n=238,932, 180,250, 103,627 and 77,961). Intensity is the summed intensity of the candidate's matched peak; shade denotes the input amount (darker, more input). (a) $log_{10}$ intensity distribution of MBR candidates per input amount; dotted lines mark the medians. (b) Percentage of candidates passing 1% FDR versus $log_{10}$ precursor intensity, in bins of 0.25 $log_{10}$ units, for MBR candidates (solid) and MS/MS-identified precursors (dashed); bins with fewer than 50 candidates are omitted, and the gray line marks 50%. (c) Median $log_{10}$ intensity of MBR candidates (filled circle) and the $log_{10}$ intensity at which the MBR pass curve in (b) crosses 50% (open diamond), per input amount; the percentage of MBR candidates passing 1% FDR is given next to each row. (d) Percolator score density of decoys (gray), MBR candidates (solid) and MS/MS-identified precursors (dashed) per input amount; the vertical line marks the lowest score passing 1% FDR.

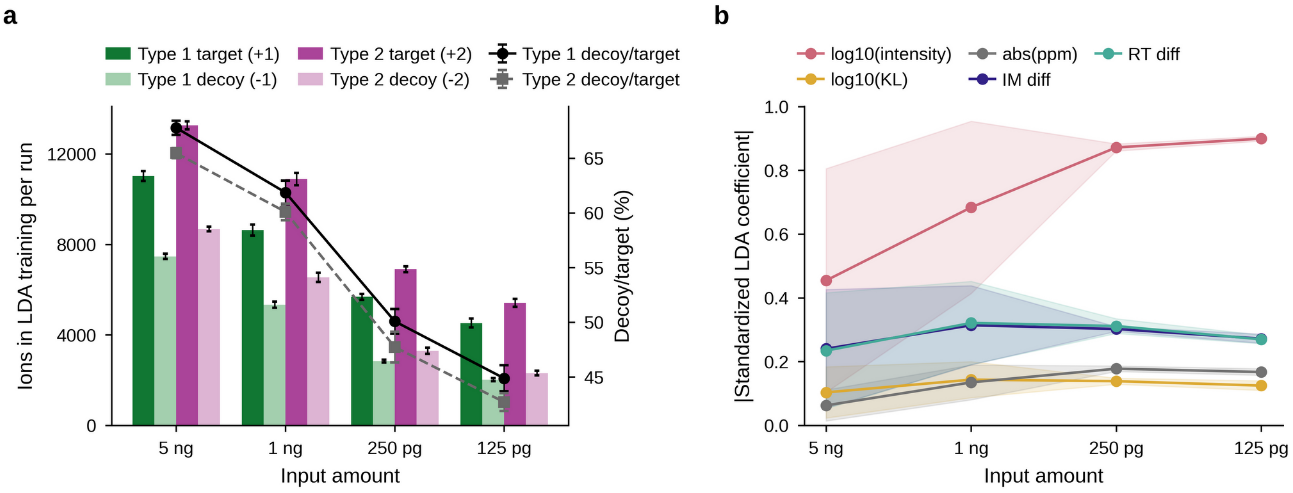


**Figure S10. IonQuant's per-run LDA training across the K562 dilution series.**

Values parsed from the IonQuant logs (1% ion FDR, MBR tolerances as in Figure 4), one entry per raw file, 10 runs per input amount. (a) Target and decoy ions entering each run's linear discriminant analysis (LDA), for IonQuant's two transfer classes logged as type 1 (+1 target, −1 decoy) and type 2 (+2 target, −2 decoy) (bars, left axis), and the decoy-to-target ratio of each type (lines, right axis). The decoy-to-target ratio falls from 68% (type 1) and 66% (type 2) at 5 ng to 45% and 43% at 125 pg, while the calibrated LDA probability threshold for 1% ion FDR falls from 0.954 to 0.935. (b) Absolute standardized LDA coefficient of each of IonQuant's five scores: $\log_{10}$ intensity, $\log_{10}$ Kullback–Leibler divergence (KL) of the isotope pattern, absolute m/z error (ppm), and IM and RT difference. Bars, points and lines show the mean; error bars and bands show ± SD across runs.

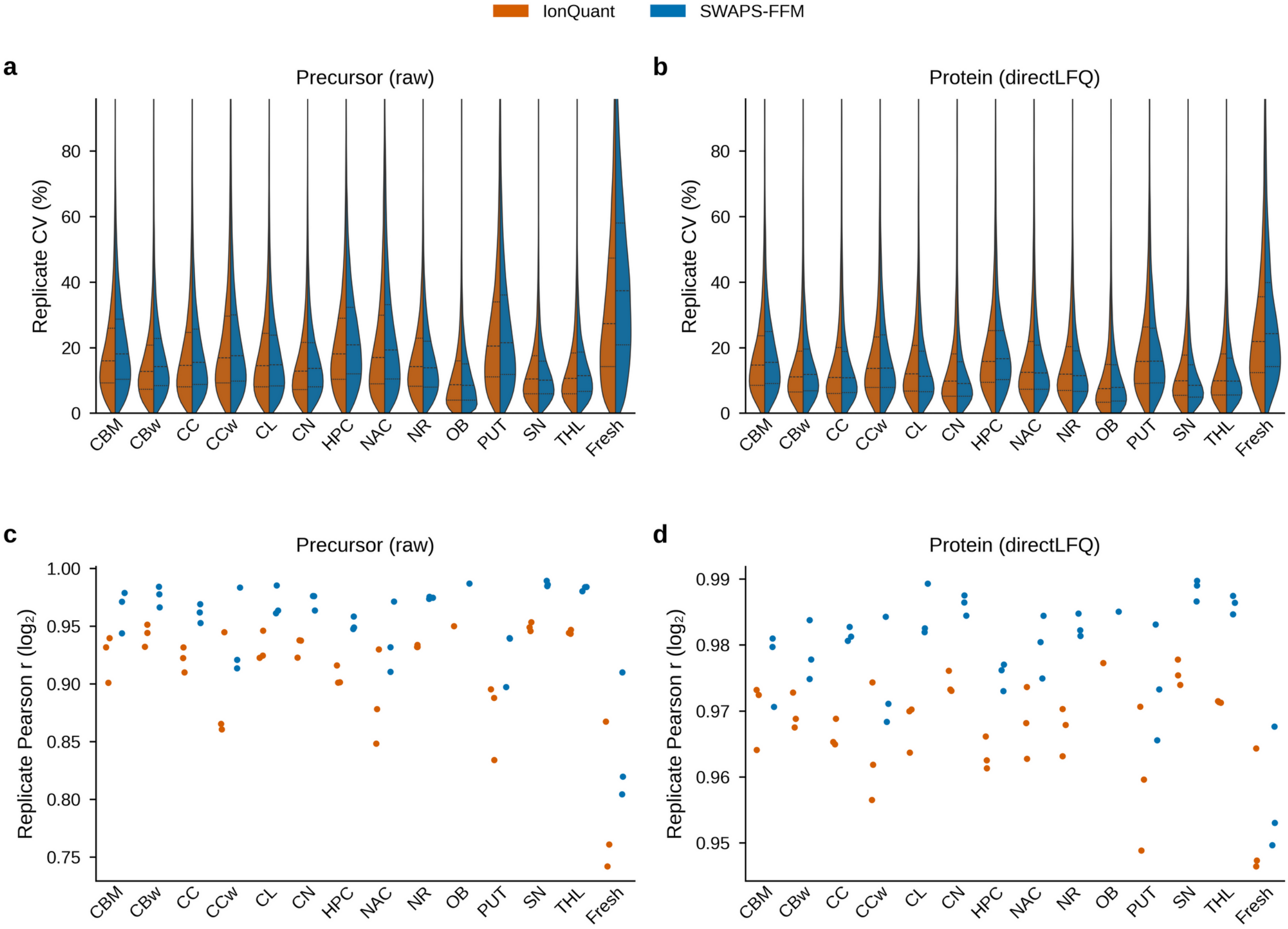


**Figure S11. Replicate precision across human brain regions.**

Thirteen brain regions and fresh-frozen cortex (Fresh), three replicates each (two for OB), were quantified by IonQuant and SWAPS-FFM with noise-floor subtraction; regions are abbreviated as in Figure 5. (a, b) Coefficient of variation (CV) across the replicates of each region for precursors (raw intensities; a) and proteins (directLFQ; b), shown as split violins (IonQuant left, SWAPS-FFM right; dashed lines, quartiles). CVs are computed on linear intensities for entries quantified in at least two replicates; the y axis is cut at the 99th percentile. (c, d) Pearson correlation of $\log_2$ intensities between each pair of replicates within a region, for precursors (c) and proteins (d).

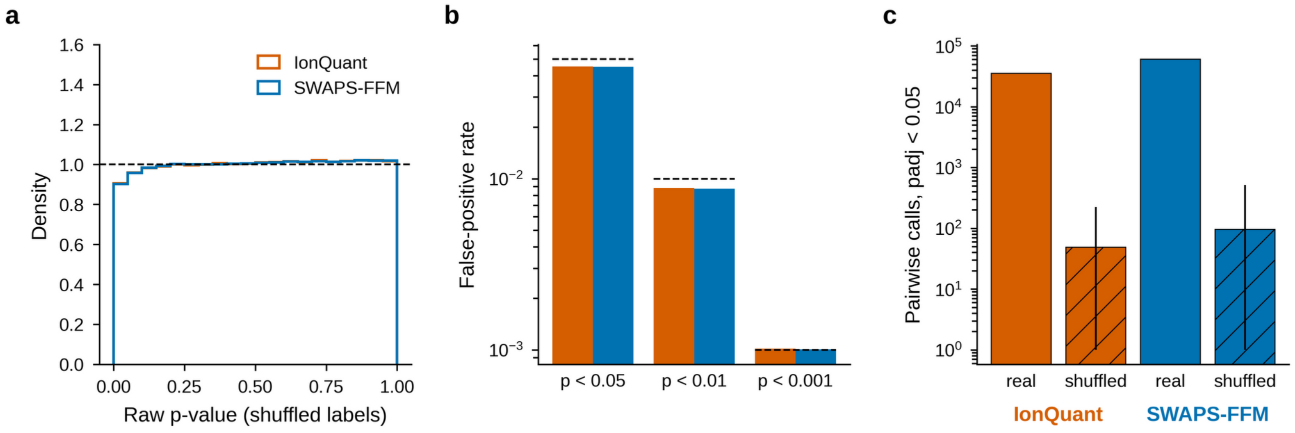


**Figure S12. Permutation control for the brain-region differential expression analysis.**

Region labels were shuffled across the 41 brain samples (group sizes preserved; 10 permutations), and the pairwise region tests of Figure 5c were re-run unchanged on the IonQuant and SWAPS-FFM (with noise-floor subtraction) protein intensities, so every call under shuffled labels is a false positive. (a) Distribution of raw p-values under shuffled labels, pooled over all permutations; a calibrated test gives a flat density of 1 (dashed line). (b) False-positive rate, the fraction of tests with raw p below 0.05, 0.01 and 0.001 under shuffled labels (mean over permutations), against the nominal rate (dashed lines): 4.5%, 0.88% and 0.10% for IonQuant and 4.5%, 0.87% and 0.10% for SWAPS-FFM. (c) Number of protein–region-pair tests with adjusted $p < 0.05$ under the real labels (solid) and under shuffled labels (hatched; mean, whiskers minimum to maximum over permutations), on a log scale. The resulting empirical FDR (mean shuffled calls / real calls) is 0.14% for IonQuant (35,779 real calls) and 0.16% for SWAPS-FFM (60,883 real calls).

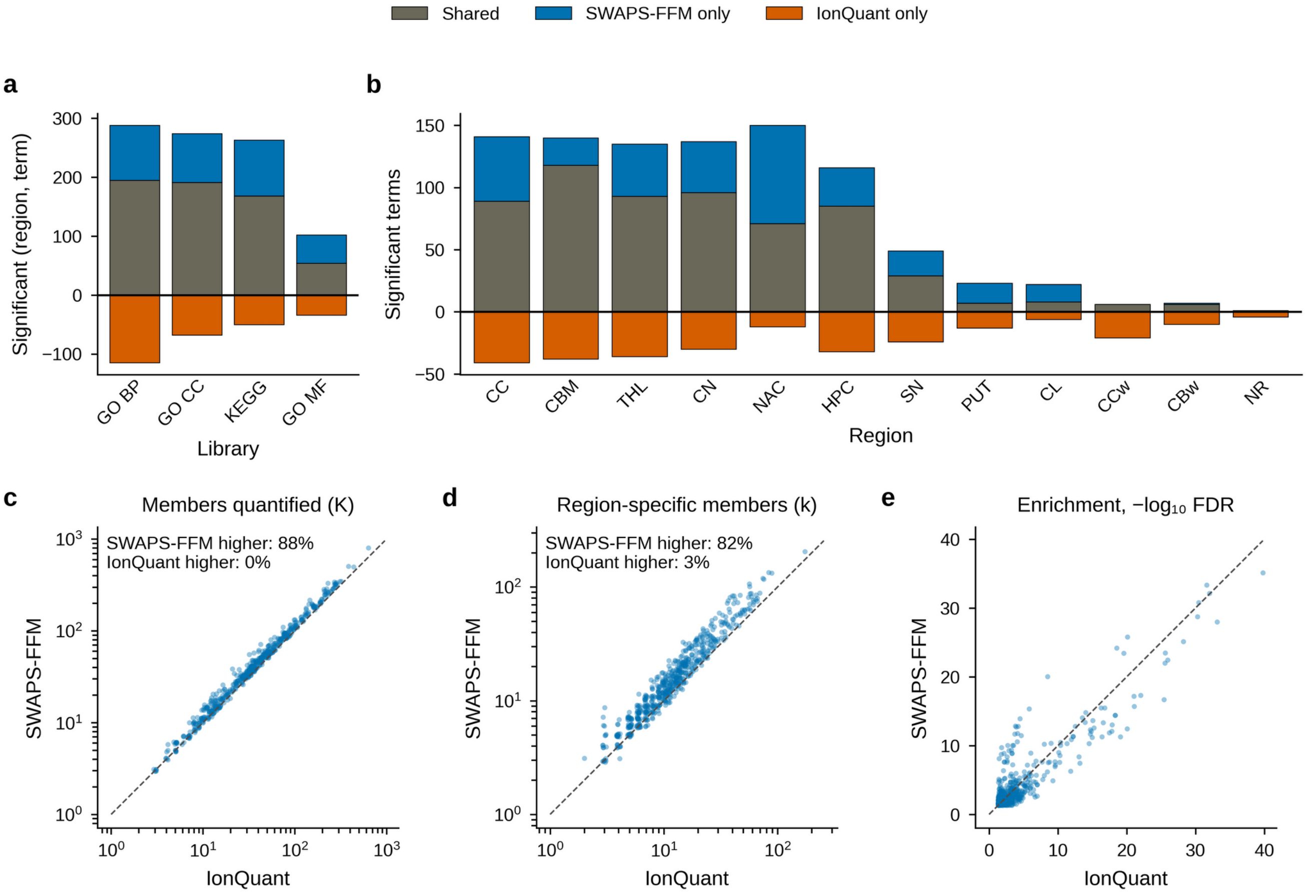


**Figure S13. Pathway over-representation among region-enriched proteins.**

Proteins significantly higher in one region than in the others (pairwise tests as in Figure 5c) were tested for over-representation in GO Biological Process, GO Cellular Component, GO Molecular Function and KEGG gene sets, separately for IonQuant and SWAPS-FFM quantification. (a, b) Significant (FDR $< 0.05$) region–term pairs per gene-set library (a) and per region (b), split into terms enriched with both tools (shared), with SWAPS-FFM only (up) and with IonQuant only (down). (c–e) For the 608 region–term pairs enriched with both tools: number of term members quantified ($K$; c), number of region-enriched term members ($k$; d) and enrichment $-\log_{10}$ FDR (e), SWAPS-FFM versus IonQuant. The dashed line marks equality; the percentage of terms with a higher value for each tool is given in the panel.

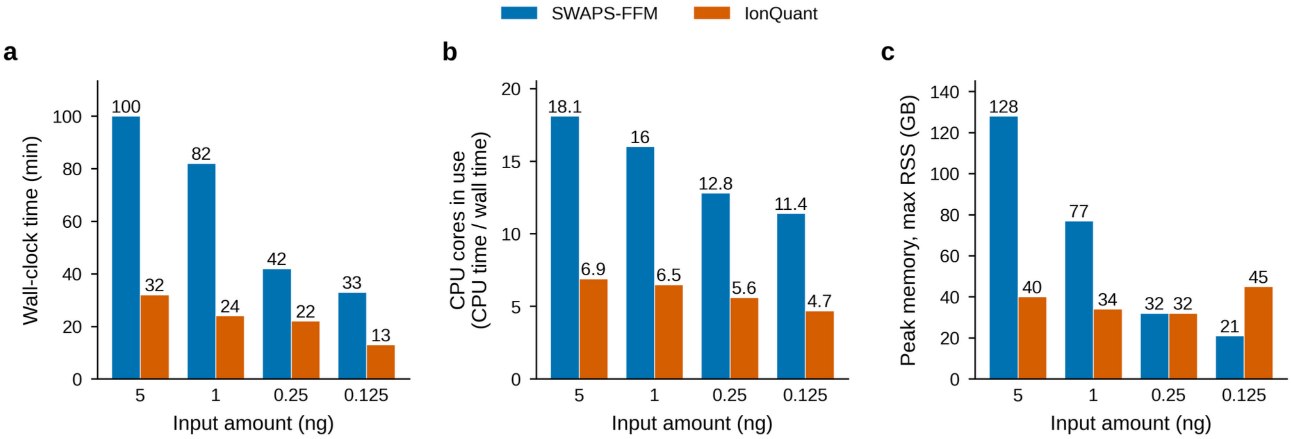


**Figure S14. Compute resources of SWAPS-FFM and IonQuant across the K562 dilution series.**

Wall-clock time (a), average number of CPU cores in use, i.e. CPU time divided by wall-clock time (b), and peak memory (maximum resident set size; c) of SWAPS-FFM and IonQuant per input amount (10 runs each), measured with /usr/bin/time -v. SWAPS-FFM values cover the full pipeline (dictionary preparation through protein quantification) and include five FDR rescoring configurations (all and MS/MS training data, semi-supervised with TDC and mix-max post-processing, and MS/MS supervised) rather than the single production configuration. Peak memory in decimal gigabytes.
