## Supplementary material for "SWAPS-FFM: Feature Morphology and Context-Aware Image-based Match-Between-Runs for Deep and Consistent MS1 Quantification in ddaPASEF": Detailed algorithm workflow

### Stepwise algorithmic workflow of SWAPS-FFM

#### SWAPS-FFM Dictionary Construction with Multiple Search Engine Support

FFM accepts search engine output from MaxQuant, FragPipe, and Sage through pluggable parsers that convert each format into a canonical pandas DataFrame. For MaxQuant, the evidence.txt file can be read at 100% FDR and, optionally, scored by Oktoberfest at 1% FDR before entering the pipeline. FragPipe PSM tables and Sage output files were parsed through dedicated adapters that harmonize column names and data types. All search engine outputs were filtered to retain only direct MS/MS identifications. Peptides were grouped by sequence, modification, and charge state into precursor ion entries, each assigned a globally unique integer index (mz_rank) corresponding to the rank order of the precursor m/z value. For each precursor, the run bearing the highest-scoring direct MS/MS identification was designated the Reference run; all other runs with a direct identification were designated Quant_Only; runs lacking a direct identification were designated Match and constitute the transfer targets.

The spatial extent of the activation image patch extracted for each precursor was derived empirically from the search engine observations rather than from fixed tolerances. All evidence entries for a given precursor were aggregated to compute for each precursor: the mean, standard deviation, minimum, and maximum of the following properties: the retention time apex (Retention time), the elution window width (Retention length), the ion mobility apex (1/K0), and the ion mobility peak width (1/K0 length). Standard deviations of single-observation precursor ions were imputed with the global mean standard deviation across all precursors for that statistic. To protect against pathological peak-width outliers inflating search windows, the maximum observed peak width for each precursor was clipped to the 1st and 99th percentile range computed across all precursors in the dataset before it entered the window calculation. The RT search window is anchored on the observed apex extremes across runs: the left boundary starts from the minimum observed apex RT, then subtracts the apex standard deviation, the clipped maximum observed peak width, and the peak-width standard deviation. The right boundary mirrors this symmetrically from the maximum observed apex RT. The IM window follows the same logic using the 1/K0 apex and 1/K0 length statistics.

Per-run RT and IM windows. These window statistics are computed on a consensus RT and 1/K0 axis rather than on each run's raw values, so that a run that elutes systematically early or late, or whose mobility calibration has drifted, still receives a window centered on where the precursor appears in that run. For each axis, a per-run offset curve (run value minus consensus value, as a function of the consensus value) is fitted from precursors directly identified by MS/MS in at least three runs; transferred (MBR) identifications are excluded. The fit alternates, over 10 iterations, between (i) a per-precursor consensus value, the mean of the offset-corrected values across runs, and (ii) per-run offsets, the median residual from the consensus within consensus-axis bins of 0.25 min (RT) or 0.02 $V·s/cm^2$ (1/K0). The IM curve is binned on consensus 1/K0 rather than on RT because mobility-calibration drift scales with 1/K0. Bins with fewer than 20 anchors in a run are linearly interpolated from neighboring supported bins and held constant beyond the outermost supported bin, each curve is smoothed with a three-bin rolling mean, and the offsets at every bin are centered to a mean of zero across runs; runs without anchors receive zero offset. Evidence RT and 1/K0 values are moved onto the consensus axes before the window statistics above are computed, and each window boundary is then mapped back onto every run by adding that run's offset interpolated at the boundary, giving each run its own RT window for scan-wise activation and its own RT and IM window for image cropping.

Other dictionary properties remain the same as in SWAPS (1).

#### Parquet-Based Activation Image I/O in SWAPS-FFM

SWAPS computes isotope-deconvolved activations frame-by-frame along the RT axis. Each batch of consecutive MS1 frames is processed together, and its activation values which are stored as sparse records (MS1 frame index, ion mobility index, mz_rank, value), are written immediately to a per-frame-batch parquet file. Records within each file are therefore ordered by RT frame, the natural processing order: a single precursor's activations are scattered across as many files as there are RT batches covering its elution window.

Feature matching requires the complete two-dimensional (2D) RT × IM image for each precursor, so this per-frame-batch layout is ill-suited for downstream retrieval. A one-time preprocessing step addresses this: DuckDB reads all per-frame-batch files in a single pass, re-sorts all records globally by mz_rank, and writes a single merged parquet. In this layout, all RT frames for a given precursor are co-located, so reconstructing the full RT × IM image requires reading only the rows of that precursor from one contiguous location.

#### Feature-Feature Match

For each precursor, FFM collected activation images from all runs. The run’s designated Reference contributed both the alignment template and the activation anchor, i.e. the RT × IM coordinate of a MS/MS identification. Quant_Only runs also contributed known anchor coordinates. Match runs contributed images but no anchor; their quantification regions were determined entirely by the consensus segmentation.

**Image Alignment.** All images were log-transformed with base 2 and resized to the shape of the reference image. A template patch was extracted from the resized reference image as a bounding box spanning ±30% of each image dimension centered on the reference activation anchor. Each non-reference image was aligned to this template by computing the normalized cross-correlation (NCC) map via skimage.feature.match_template (2) and identifying the location of the maximum NCC score. Before matching, each search image was zero-padded along RT by half the template's RT height on both sides, so that the template may extend beyond the image edge by up to half its height; this extends the reachable RT shift from ±20% to ±50% of the image. The integer pixel shift between the template's anchor position and the NCC peak location defines the unconstrained shift of each run, and its NCC peak score the unconstrained template matching score. A shift is applied to an image with scipy.ndimage.shift (constant boundary, fill value 0); by default, however, the applied shift is fixed at zero (see Zero-Shift Alignment below).

**Zero-Shift Alignment.** Because the per-run RT and IM windows (see Dictionary Construction) already place every run's image crop on a common consensus axis, the crops are registered to one another before matching, and by default FFM does not apply the unconstrained shift. Instead, every candidate is scored at a fixed (0, 0) shift: the template matching score is the NCC value at zero shift, and the image enters consensus generation, segmentation and descriptor extraction unshifted. The unconstrained optimum is still located on the same NCC map, and its discrepancy from the fixed position, i.e., the RT and IM shift of the optimum and its gain in NCC score over the zero-shift score, is retained for scoring (delta_shift_rt, delta_shift_im, delta_template_matching_score). For data without per-run windows, FFM can instead center each candidate on a precalibrated per-run-pair shift table (0.4-minute retention-time bins, modal joint shift of the top 20% of NCC matches per bin, calibrated from up to 500 retention-time-stratified precursors).

**Consensus Image Generation.** Aligned images from runs where MS/MS identifications are available were averaged pixel-wise, in linear intensity space, to produce a consensus image. This linear consensus was denoised with a Gaussian filter (size = [1, 2] in the RT and IM dimensions), had connected components below three pixels removed with remove_small_objects, and was only then log-transformed (log2(1+x)).

**Consensus Image Segmentation.** Watershed segmentation (3, 4) was then applied to the denoised, log-transformed consensus using a prominence-based seed detection scheme. Specifically, seeds were identified by skimage.morphology.h_maxima applied directly to the consensus image; percentile normalization before h_maxima is supported but disabled by default, so h_rel acts as an absolute prominence threshold in the image's own log2(1+x) units. A pixel was accepted as a seed only if it rose at least h_rel = 0.001 above its surrounding saddle and fell within the foreground mask (pixels exceeding intensity of 1) in order to suppress spurious seeds from noise ripples and minor shoulders without requiring a fixed minimum inter-peak distance. Seeds were then grown into watershed basins by flood-filling the inverted consensus from each seed, restricted to the foreground mask, with compactness = 0.001.

After segmentation, each anchor was assigned to a watershed label by one of two rules: if the anchor fell within a labeled region, it was snapped to the nearest detected peak within the same label; if it fell in background, it was jumped to the nearest labeled pixel and then snapped to the nearest peak in that label's region, provided the jump did not exceed a per-axis distance limit of 10 pixels in each dimension. An anchor whose nearest labeled pixel lay beyond this limit on either axis was discarded instead of snapped. The label carrying the snapped anchor was recorded as the target label.

A minimum label-span check was applied after snapping: the RT and IM pixel span of the union of all target labels was measured, and if either span fell below a configured per-axis minimum (2 RT pixels and 5 IM pixels by default), indicating a degenerate segmentation, the watershed result was discarded, and the fallback was applied. The fallback was also triggered when no peaks were detected. In the fallback, a rectangular bounding box spanning ±30% of each image dimension, centered on the mean anchor position, was used as the label region; pixels within the box with nonzero consensus intensity were assigned label 1, and each anchor was snapped to its own coordinate without peak refinement. Segmentation can be bypassed entirely by setting apply_seg = False, in which case the bounding box fallback is applied unconditionally; the default is apply_seg = True.

**Image Descriptor Generation.** Three descriptors were computed for the consensus peak and for each per-run peak to characterize local morphology.

SIFT (5). The image was first rescaled to 8-bit via min-max normalization. The descriptor was computed directly on the log-transformed image at the snapped anchor coordinate, with patch size set to 60% of the shorter image dimension and orientation fixed at 0° since images are pre-aligned. Two features were derived from the 128-dimensional descriptor pair: sift_similarities: L2 distance converted to a score of $\exp(-d / 362)$ ranging between [0, 1]. sift_distance: raw Euclidean distance on the two vectors.

Zernike moments (6). The bounding box of the segmented watershed region was cropped from the same log-transformed, denoised image used for SIFT. If either side of the bounding box was shorter than 18 pixels, that side was symmetrically padded to 18 pixels (clamped to the image boundary) before descriptor computation, ensuring a minimum region size for stable moment estimation. Within this crop, intensities were clipped to the 1st and 99th percentile range and min-max normalized to 8-bit; crops whose post-clip intensity range fell below $10^{-6}$ were treated as flat and assigned an all-zero descriptor without computing moments. Zernike moments were then computed up to degree 8, with the moment center fixed at the crop's own geometric center (not a computed intensity centroid) and radius = min(roi.shape) // 2, so the moment disk fits entirely within the shorter side of the crop. Two features were derived: zernike_similarities: cosine distance (scipy.spatial.distance.cosine) rescaled to [0, 1] as (1 − cosine_distance + 1) / 2, then further transformed as $-\log(1 - \text{similarity} + 10^{-8})$. This log transform stretches the high-similarity tail, making the feature more discriminative near perfect descriptor matches. zernike_distance: each Zernike moment vector is L2-normalized to unit length first, then the Euclidean distance between the two unit vectors is computed. This makes the distance scale-invariant with respect to the overall magnitude of the descriptor.

**Noise Floor Extraction.** A dataset-level background intensity estimate was computed once per dataset directly on raw activation images, independent of FDR control. 100 precursor candidates were sampled at random from the dictionary, and each candidate's raw activation image was retrieved from every run in which it had activation data. Within each image, all pixels above zero intensity were pooled across every sampled candidate and every run. A two-component Gaussian mixture model (7) was fit to the pooled intensity distribution, log2(1+x)-transformed when its range spanned more than 50-fold. The mixture was seeded at the pooled distribution's two local density maxima, identified from a kernel density estimate, instead of at scikit-learn's default single k-means-derived starting point. The dataset's noise floor (noise_mean) was the mean of the raw, untransformed pixel intensities, weighted by each pixel's fitted posterior responsibility for the lower-intensity component. When enabled, this correction was applied after FDR control to every quantified peak, i.e., directly identified (Reference and Quant_Only) as well as FDR-passed MBR transfers. For each quantified peak, its own segmented peak area was multiplied by noise_mean to obtain a background estimate, which was subtracted from intensity_sum and clipped at zero if the result was negative. The corrected intensity_sum was the value carried into directLFQ.

#### False Discovery Rate Control

**Target-Decoy Approach.** FFM implements various decoy-construction strategies, differing in how and what part of the candidate's raw image is corrupted. More than one strategy can be requested for the same run, each contributing its own labeled decoy row. Peptide_swap and bbox_swap were used in the benchmark. In Peptide_swap, the candidate's entire raw activation image is substituted with that of the sampled foreign candidate; in bbox_swap, only an anchor-centered box (half-width 30% of each image dimension by default) covering the peak's expected footprint is substituted, with the corresponding center-cropped patch of the sampled foreign candidate's own raw image; sampling is retried up to a configured number of times (default 5) if the initial draw yields an all-zero patch. The production pipeline defaults to bbox_swap. The decoy image is matched to the target's reference template in the same way and, like its target, scored at the fixed zero shift by default, with its own unconstrained optimum recorded for the discrepancy features. However, no consensus segmentation is generated on decoys, peak properties are then extracted using the existing target consensus watershed label mask. Before normalizing features for scoring, an intensity pre-filter, default to 100, removes matches whose segmented total intensity falls below the specified threshold before scoring.

**Feature Set and Normalization.** The RT and IM shifts of each run (rt_shift, im_shift) are the absolute difference between the unconstrained shift of the consensus and that of the run; as the consensus is its own reference, this equals the run's absolute unconstrained shift. They were normalized per (reference run, matched run) pair using the mean and standard deviation computed from target rows only, applied identically to target and decoy tables, yielding a signed z-score and its absolute value for each axis; only the absolute-scaled versions (rt_shift_abs_scaled, im_shift_abs_scaled) were retained as scoring features. Under the default zero-shift alignment the raw shifts equal delta_shift_rt and delta_shift_im and are therefore not used as separate features. By default, 13 features were passed to the FDR classifier: absolute scaled RT shift, absolute scaled IM shift, template matching score, SIFT similarity, SIFT distance, Zernike similarity, Zernike distance, the count of confounding candidates, the Pearson correlations between each run's RT and IM intensity profiles and the consensus (rt_profile_corr, im_profile_corr), and the discrepancies between the zero-shift and the unconstrained alignment in RT shift, IM shift and template matching score (delta_shift_rt, delta_shift_im, delta_template_matching_score). No additional table-wide normalization was applied to these features beyond Percolator's own internal feature standardization during training.

**Scoring Workflow.** All candidate activation images in all runs have quantification and feature values; however, only the candidate-run combinations where no identifications are available (Match candidates) are scored, while those with existing MS/MS identifications (Reference/Quant_Only) are accepted as-is and excluded from scoring by default. FDR control is configured along two independent axes: which candidate-run rows train the scoring model, and how the model is trained. Three combinations are supported:

All targets, semi-supervised (default). Every candidate-run combination is used for training Percolator (v3.07.1) (8, 9) in its standard semi-supervised mode: separate target-decoy search (`-I separate`).

MS/MS-trusted targets, semi-supervised. Training is restricted to a trusted pool: MS/MS-confirmed (Reference/Quant_Only) target rows plus a matched, balanced sample of decoy rows (1:1 by default). Percolator's semi-supervised training is run on this trusted pool alone; the resulting feature weights are then frozen and applied, with no further retraining, to score every row of the full candidate population (Percolator's static-model mode, `--static --init-weights`) (10).

MS/MS-trusted targets, supervised. The same trusted training pool is used, but instead of Percolator's iterative pseudo-label refinement, a linear support vector classifier is fit directly with fixed labels (trusted target = 1, decoy = 0), using the same class-weight cross-validated grid search Percolator's own semi-supervised model used internally per implementation in mokapot (11) to isolate the effect of the training procedure from the underlying classifier.

For semi-supervised combinations, results were generated under target-decoy competition post-processing for q-value and posterior error probability assignment (`-Y`) or mix-max post-processing (`-y`) (12). Across all combinations, scored candidates were filtered at a 1% FDR threshold by default before entering downstream quantification.
